# FGFR3 gain-of-function cellular models reveal cilia and senescence modulation by infigratinib and prostaglandin agonists

**DOI:** 10.64898/2026.12.03.771077

**Authors:** Gianluca Ricci, Jean-Philippe Annereau, Laurence Legeai Mallet

## Abstract

Gain of function mutations of the fibroblast growth factor receptor 3 (FGFR3) result in dwarfisms, such as achondroplasia (ACH), hypochondroplasia (HCH) and the more severe thanatophoric dysplasia type I and II (TD1, TD2). These mutations lead to, to varying degree, narrow thorax, short ribs and limbs, brachydactyly, platyspondyly and macrocephaly. It has been reported that variants in the FGFR3 gene cause both reversible senescence due to the activation of the P21 protein and abnormalities in primary cilia (PCs) in ACH and TD. Here we show that PC defects, a senescence-like state and SASP-associated gene expression occur in ACH, HCH, TD1, TD2 cell lines derived from both human fetuses and *Fgfr3* mouse models, suggesting that PC defects could contribute to the emergence of a senescence-like phenotype in this context. We also demonstrate that treating the human cell lines and the mouse primary cells with the pan-FGFR inhibitor Infigratinib reduced both the PC defect and the senescence activation. Finally, we explored a new therapeutic angle for FGFR3 related diseases by targeting the PC, and evaluated the effects of different prostaglandin agonists (MDT-327 and alprostadil), which have been recently investigated as potential treatment for classical ciliopathies, on ciliogenesis and senescence markers modulation in the context of FGFR3 related diseases.

## INTRODUCTION

Primary cilia (PC) are microtubule-based, membrane-enclosed organelles that project from the surface of most vertebrate cells and act as signaling compartments for pathways including Hedgehog, Wnt, PDGF and mechanosensing (1). In cartilage, every chondrocyte possesses a PC, whose length and orientation vary across growth plate zones and increase during hypertrophy (2,3). Chondrocyte PC also function as mechanosensor, with mechanical stimulation promoting calcium-dependent signaling required for anabolic responses such as type II collagen and BMP-2 expression (4). Accordingly, conditional deletion of Ift88, a core intraflagellar transport protein required for the assembly and maintenance of primary cilia, disrupts Hedgehog signaling, reduces cartilage strength and produces an osteoarthritis-like phenotype (5–7).

PC dysfunction is not only relevant to cartilage homeostasis but is itself a cause of skeletal disease. The skeletal ciliopathies are a group of autosomal recessive chondrodysplasias that includes Jeune asphyxiating thoracic dystrophy, the short rib-polydactyly syndromes, Ellis-van Creveld syndrome and cranioectodermal dysplasia. They are caused by mutations in genes encoding intraflagellar transport proteins and other PC components, and are characterized by short ribs, a narrow thorax, short limbs and polydactyly, often accompanied by cystic kidney disease or retinal degeneration (8–10).

Gain-of-function mutations (GOF) in FGFR3 cause skeletal dysplasias ranging from achondroplasia (ACH) and hypochondroplasia (HCH) to the lethal thanatophoric dysplasias TD1 and TD2. Constitutive FGFR3 activation suppresses chondrocyte proliferation and hypertrophic differentiation through pathways including MAPK/ERK and STAT1, resulting in impaired skeletal growth (11–13). Recent work further identified the resting zone as a target of pathological FGFR3 signaling through CREB-dependent mechanisms (14).

Increasing evidence links FGFR3 signaling to PC. Sustained FGFR3 activation shortens chondrocyte cilia, and this defect contributes to the skeletal phenotype of ACH and TD, leading to the proposal that these disorders may be considered ciliopathies-like condition (15,16). FGFR3 localizes to the PC and regulates ciliary length through phosphorylation and inhibition of intestinal cell kinase (ICK), a regulator of ciliary length and retrograde intraflagellar transport (17). Consistently, pharmacological modulation of ciliogenesis with (-)-epicatechin, a flavan-3-ol polyphenol studied mainly for effects through nitric oxide signalling and mitochondrial biogenesis, antagonist of FGFR3, partially rescues bone growth in an *Ach* mouse model (18).

Cellular senescence is characterized by stable cell-cycle arrest mediated by the p53/p21 and p16/Rb pathways and accompanied by the senescence-associated secretory phenotype (SASP), including IL-6, IL-8 and MMP-13 (19,20). PC are also closely linked to senescence: senescent cells display altered ciliary frequency and length, while impaired cilium resorption can induce senescence through Aurora kinase A inhibition and centrosome dysfunction (21,22). A stress-induced cilium-to-PML nuclear body (PML-NB) pathway has further been shown to promote senescence through ciliary ARL GTPases, UBC9 and FBF1 (23). In FGFR3-related dysplasias, activating signaling induces a reversible senescence phenotype in chondrocytes, including STAT1-dependent induction of p21 and INK4 inhibitors (24–26). However, whether FGFR3-induced ciliary defects contribute to senescence or instead result from it remains unclear.

Therapeutic approaches targeting FGFR3 or ciliary function are therefore of solid interest. With previous pre-clinical studies in *Ach* and *Hch* mouse models (27,28) and ongoing pediatric clinical, the pan-FGFR inhibitor (infigratinib) has increased annualized height velocity in children with ACH in phase 3 clinical trials (29,30). In parallel, prostaglandin receptor agonists such as taprenepag, a selective EP2 agonist, and alprostadil have been shown to promote ciliogenesis and rescue ciliary or renal phenotypes in classical ciliopathy models (31–33). These effects are linked to significant activation of the prostaglandin-cAMP axis and enhanced anterograde intraflagellar transport (34,35). Thus, targeting ciliary function through prostaglandin signaling may represent a complementary approach to direct FGFR3 inhibition.

In this study we quantified primary cilia, the PML-NB number and different senescence markers transcripts in different models of FGFR3 diseases: Human immortalized chondrocytes derived from fetuses with ACH, TD1 and TD2 (36) and mouse primary chondrocytes derived from *Ach*-like fgfr3^Y367C/+^ and *Hch* fgfr3^N534K/+^ mouse models (37,38).

Successively we tested the effects of the reference compound for ACH, Infigratinib, and different prostaglandin agonists of different specificity profile, already proposed for future ciliopathies treatment, on those markers.

## RESULTS

### FGFR3 human immortalized chondrocytes derived from fetuses show impaired ciliogenesis and increased senescence-related markers levels

First, we analysed PC in human immortalized cells. PC were quantified and measured in human immortalized chondrocytes derived from fetuses with ACH (G380R), TD1 (G370C) and TD2 (K650E) (36)

For the PC quantification we used two independent approaches: manual counting of around 500 cilia per condition, evenly distributed across 21 microscopic fields in 3 different experiments, and automated high-throughput quantification, with the Harmony 4.9 software at the Opera Phenix confocal microscope, so that a subtle but reproducible effect would not rest on observer scoring alone.

Here, the results showed represent the one carried out with the manual analysis while the results of the automated protocol, together with a comparison of the two methodologies, are displayed in supplementary figure 2 and table 2. The results obtained using the manual method appeared to be more precise and are described in this result section.

All mutant cell lines showed a lower proportion of ciliated cells compared with the control (CTL). The percentage of PC-positive cells over the total number of cells was 76 ± 6.44% in CTL, compared with 51.20 ± 1.61 %, 68.61 ± 6.12 % and 60.31 ± 9.22 % in ACH, TD1 and TD2, respectively (Figure 1.A). These results indicate reduced ciliogenesis in FGFR3 gain-of-function (GOF) cell lines.

**Fig. 1.**
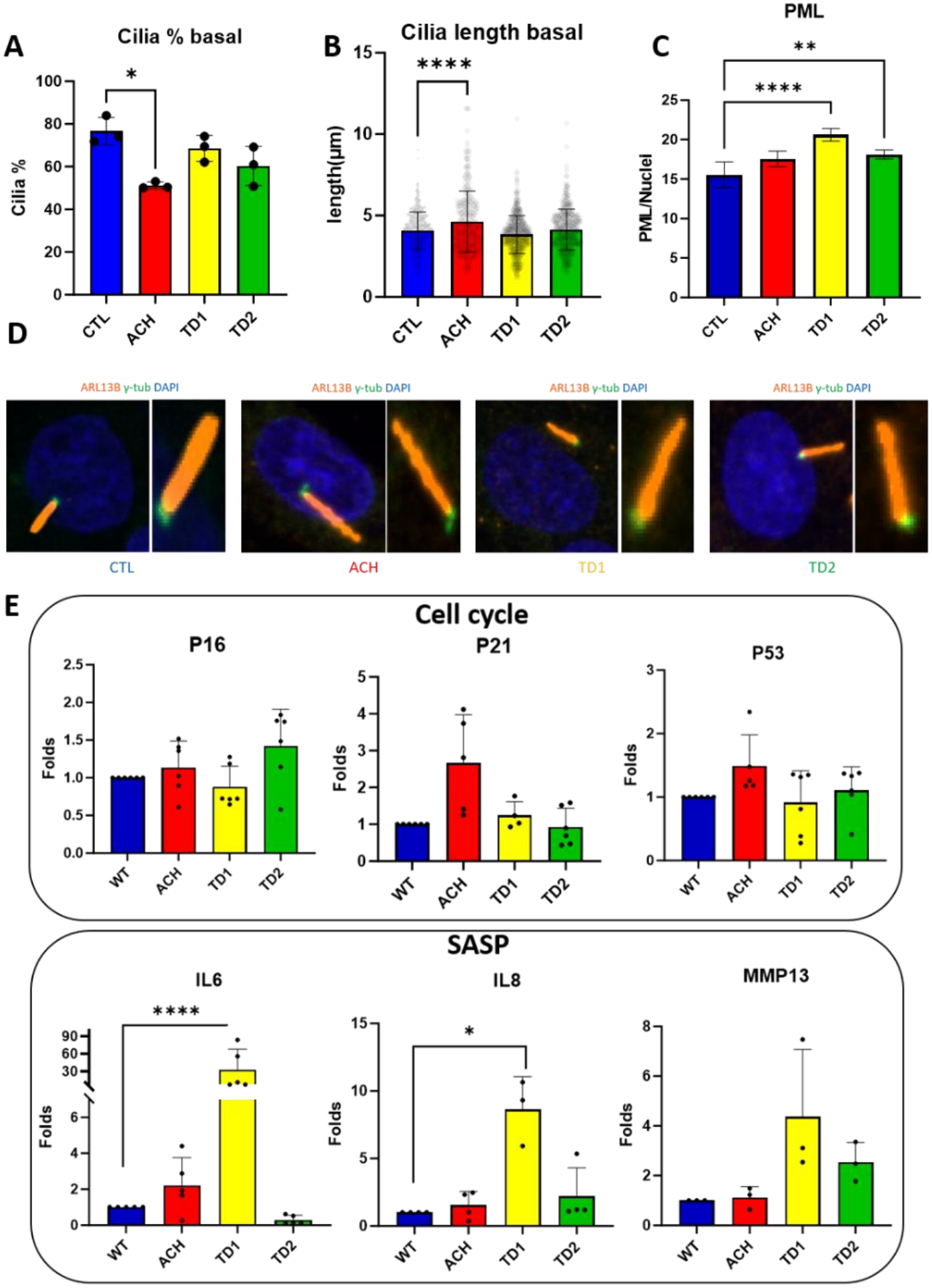
FGFR3 human immortalized chondrocytes derived from fetuses show impaired ciliogenesis and increased senescence markers. **A)** Graphical representation of the PC positive cells in CTL, ACH, TD1, TD2 cell lines. Result expressed as percentage of PC positive cells over basal body positive cells. (n=3). **B)** Graphical representation of the PC length in CTL, ACH, TD1, TD2 cell lines. (n=3). **C)** Graphical representation of the PML-NB number in CTL, ACH, TD1, TD2 cell lines (n=6). **D)** Representative confocal microscopy images of human immortalized chondrocytes PC immunolabeled with ARL13b (red) for cilia membrane, γ-tubulin (green) for the basal body and DAPI (blue) for cell nuclei **E)** RNA expression fold change for *P16, P21, P53, IL6, IL8, MMP13*. Statistics of the RNA fold change was performed on the Δct. Data are presented as the mean ± SD. Ns non-significant; *P<0.05; **P<0.01; ***P<0.001; ****P<0.0001 by two-way Anova multiple comparison test.

Cilia length was measured in parallel in the same experiment. ACH and TD2 showed slightly longer cilia than CTL, 4.636 ± 1.873 µM and 4.137 ± 1.264 µM respectively, against the 4.077 ± 1.140 µM in CTL. In contrast, TD1 displayed shorter cilia, with a length of 3.830 ± 1.164 µM (Figure 1.B, 1D). Together, these findings indicate impaired or deregulated ciliogenesis in FGFR3 mutant chondrocytes.

Given the observed ciliary defects, we investigated whether they were associated with a senescence-like phenotype. As PML-NB have been linked to primary cilium-induced senescence, their number was quantified under the same experimental conditions. PML-NB were increased in all mutant cell lines compared with CTL, from 15.535 ± 1.633 in CTL to 17.552 ± 1.001 in ACH, 20.611 ± 0.791 in TD1 and 18.121 ± 0.572 in TD2 (Figure 1C). These results indicate that FGFR3 GOF mutations are associated with increased PML-NB numbers, potentially in relation to the observed ciliary defects. Although the changes in PML-NB percentage are small in absolute terms, variations of comparable magnitude have been shown to be functionally meaningful in earlier work (23).

To better characterise the senescence state, RT-PCR was performed to quantify genes involved in cell-cycle regulation and SASP transcripts production. Statistical analyses were performed on Δct values, while fold changes are shown graphically (Figure 1E). *CDKN2A* (p16), cyclin-dependent kinase inhibitor and canonical senescence marker, expression remained comparable to CTL in all cell lines, with a small, non-significant increase in TD2 (3.247 ± 0.431 Δct, 1.424 folds) compared with CTL (3.659 ± 0.333 Δct). *CDKN1A* (p21), another cyclin-dependent kinase involved in P53 mediated senescence, expression was increased in ACH (3.678 ± 1.404 Δct, 2.668 folds), but remained similar to CTL (4.436 ± 0.375 Δct) in TD1 (4.584 ± 0.665 Δct, 1.242 folds) and TD2 (4.717 ± 0.637 Δct, 0.935 folds). *TP53* (p53) tumour suppressor gene was slightly increased in ACH (4.423 ± 0.990 Δct, 1.488 folds) compared with CTL (4.995 ± 0.541 Δct).

Among the analysed SASP factors, *IL6*, an inflammatory cytokine core component of the SASP, expression was induced in ACH (12.401 ± 1.356 Δct, 2.233 folds) and strongly induced in TD1 (8.781 ± 1.301 Δct, 33.109 folds), whereas it was reduced in TD2 (15.267 ± 1.301 Δct, 0.297 folds) compared with CTL (13.077 ± 0.384 Δct). Another inflammatory SASP cytokine *CXCL8* (IL-8) expression was increased in ACH (11.770 ± 0.658 Δct, 1.54 folds), TD1 (9.352 ± 0.39 Δct, 8.62 folds) and TD2 (11.368 ± 0.862 Δct, 2.30 folds) compared with CTL (12.129 ± 0.987 Δct). Finally, the expression of the collagenase degrading type II collagen enzyme, *MMP13,* was increased in TD1 (13.633 ± 0.989 Δct, 4.378 folds) and TD2 (14.312 ± 1.451 Δct, 2.540 folds) compared with CTL (15.271 ± 1.188 Δct). These findings indicate altered expression of cell-cycle and SASP-associated genes, with a more pronounced cell-cycle phenotype in ACH and a broader SASP response in TD1. The whole picture including defective ciliogenesis, augmented PML-NB and reinforced SASP transcription suggest an active senescence-like state in FGFR3 mutant cell lines, accompanied by defective ciliogenesis.

### ACH cell line responds to treatment with both Infigratinib and Alprostadil

ACH immortalized cell line expresses a heterozygous variant (p.Gly380Arg) localized in the transmembrane domain of FGFR3 (Figure 2A). After the characterization of PC, PML-NB and senescence transcripts at the basal level in the ACH TD1 and TD2 human immortalized chondrocytes cell lines, we tested the effects of different molecules on those same markers. The pharmacological investigation was performed following two different ways, the first was to act directly on the FGFR3 over-activated receptor with the pan-FGFR inhibitor Infigratinib (as cited in the figure 2B-E, TKI, 0.1µM) and the second was to try a new therapeutic angle for FGFR3 related diseases by acting on the PC. For this second pathway we tested the effect alprostadil (as cited in the figure 2B-E, ALP, 2 µM), a prostaglandin E1 analogue with activity at EP receptors, previously linked to the treatment of retinal and renal ciliopathies. This molecule induces a local increase in cAMP concentration, confirmed in this model (Supplementary figure 1). As described in the previously ACH immortalized cell line showed a reduced lower number of PC-positive cells and longer cilia compared to control (Figure 1 A-C).

**Fig. 2.**
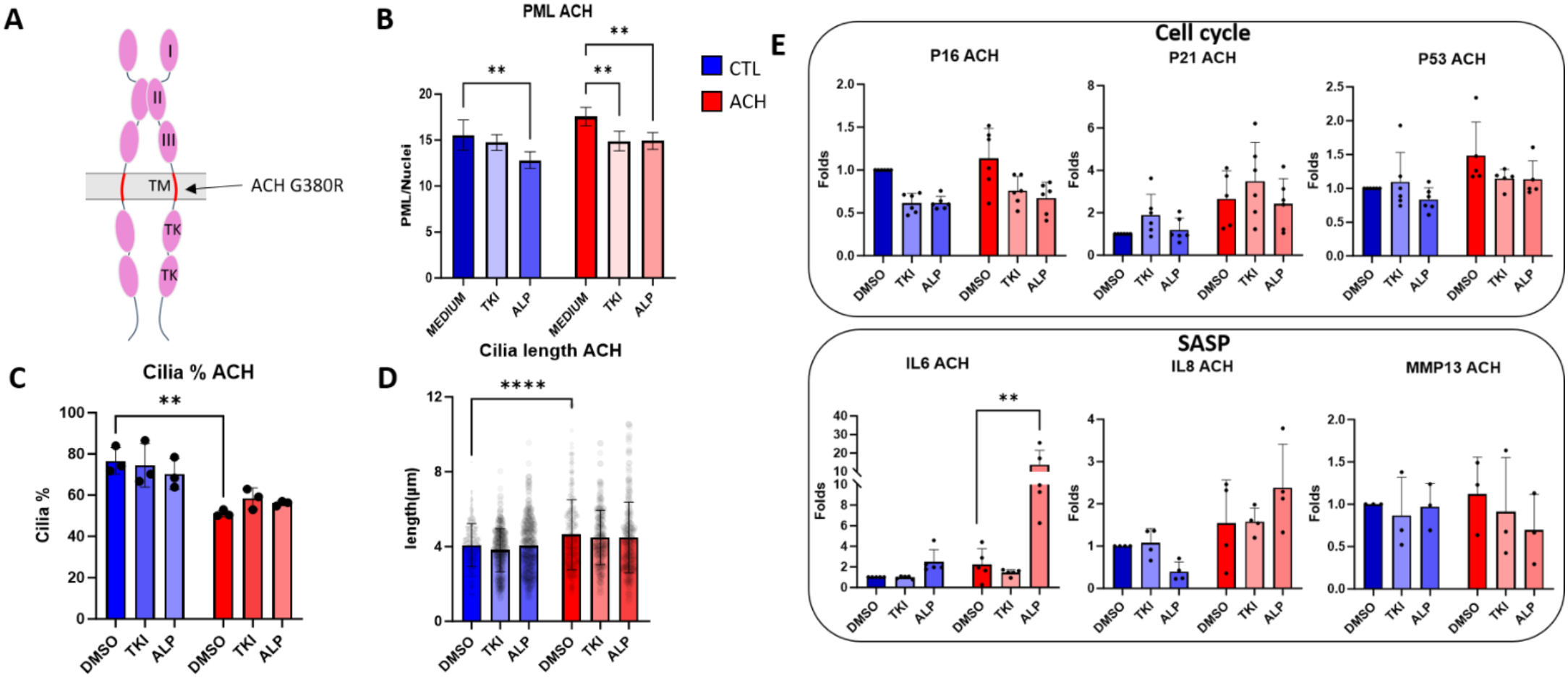
Effects of treatment with TKI and ALP on FGFR3 human immortalized chondrocytes derived from ACH fetus **A)** Schematic illustration of the G380R mutation in the FGFR3 protein. **B)** Graphical representation of the effects of TKI and ALP on the PML-NB number in CTL and ACH cell lines (n=6) **C)** Representation of the effect of TKI and ALP on the ciliogenesis process in CTL and ACH cell lines (n=3) **D)** Graphical representation of the PC length in CTL and ACH cell lines after TKI and ALP administration. Each dot represent a single primary cilium (n=3). **E)** RNA expression fold change for *p16, p21, p53, IL6, IL8, MMP13* after TKI and ALP treatment in CTL and ACH cell lines. Statistics of the RNA levels change was performed on the Δct. Data are presented as the mean ± SD. Ns non-significant; *P<0.05; **P<0.01; ***P<0.001; ****P<0.0001 by two-way Anova multiple comparison test.

The treatment with both TKI and ALP were able to induce ciliogenesis in the ACH cell lines and slightly shorten the cilia length. In particular treatment with TKI increased the cilia frequency to 58.35 ± 5.06 % and reduced the length to 4.495 ± 1.145 µm while ALP increased cilia percentage to 56.09 ± 1.17 % and reduced length to 4.482 ± 1.900 µm (Figure 2 C,D). Although the effects of the treatments are not statistically significant it is still evident how both treatments are able to modulate the ciliogenesis defects in the ACH cell line. The improvement of ciliogenesis after treatments with TKI reflects how FGFR3 GOF mutation could be causal for the impaired ciliogenesis process in this cell line.

Moving to the senescence related markers both treatment with TKI and ALP were able to reduce the number of PML-NB inside the nucleus with a total number of 14.900 ± 1.060 and 14.922 ± 0.991 respectively, significant against the 17.552 ± 1.001 of the ACH cell line basal level and interestingly in the same range as the CTL cell line (15.535 ± 1.633) (Figure 2 B). Being that both treatments, directed trough the FGFR3 receptor or directly to the PC, rescued PML-NB number we can hypothesize that their increase may be due to the ciliary defect induced by the G380R mutation in the FGFR3 gene.

Regarding the effects of the treatments on the RT-PCR markers no condition reached statistical significance. Still some trends may be relevant for this study. Both molecules were able to reduce *CDKN2A (p16)* levels, 4.088 ± 0.493 Δct (0.759 folds) for TKI and 4.279 ± 0.391 Δct (0.674 folds) for ALP, compared with the basal level (3.543 ± 0.646 Δct 1.135 folds).

*CDKN1A (p21)* transcripts were slightly increased after treatment with TKI (2.820 ± 1.055 Δct, 3.499 folds) against the basal level (3.678 ± 1.403 Δct, 2.668 folds).

*TP53 (p53)* transcript levels were also decreased after treatment with both TKI (4.758 ± 0.688 Δct, 1. 144 folds) and ALP (4.701 ± 0.884, 1.134 folds) against the 4.423 ± 0.990 (1.488 folds) of the basal condition (Figure 2E).

Regarding the SASP molecules surprisingly the two treatments started to behave differently, indeed while treatment with TKI reduces, or at least leave unchanged, SASP gene transcripts levels, ALP led to a strong induction of these transcripts.

In particular IL6 levels was strongly induced after treatment with ALP (9.488 ± 0.876 Δct, 13.633 folds) while it while it was slightly reduced after TKI administration (12.875 ± 0.432 Δct, 1.443 folds) compared to basal (12.401 ± 1.356 Δct, 2.223 folds)

The same effect was observed also for the IL8 transcripts with an increase for the ALP condition (10.977 ± 0.658 Δct, 2.381 folds) and almost no changes for the TKI condition (11.490 ± 0.891 Δct, 1.583 folds) (Figure 2E).

Taken together these results suggest that while both molecules are able to modulate ciliogenesis and, partially, the senescence-like induction (PML-NB and cell cycle genes), the treatment with ALP lead to an increased SASP molecules genes transcription that was not observed with the TKI in the ACH human immortalized chondrocytes cell line. Our hypothesis is that the treatment with ALP also act on the inflammation process through the NFkβ pathway with the same readouts as the SASP (*IL6, IL8, MMP13*) making it hard to distinguish between these two processes at this level.

### TD1 cell line responds to treatment with both Infigratinib and Alprostadil

Next, we studied TD1 human immortalized chondrocytes cell line, the p.Gly370Cys variant is localized in the transmembrane domain of the protein (figure 3A). As described in the previously TD1 cell lines showed a reduced ratio of PC-positive cells and shorter cilia compared to the control cells (Figure 1A-C). We analyzed the impact of TKI and ALP treatment on PC. The treatment with both TKI and ALP were able to induce ciliogenesis in TD1. TKI slightly reduced cilia length while ALP was able to increase it. TKI treatment increased the cilia frequency to 76.14 ± 9.27 % and reduced the length to 3.69 ± 1.129µm while ALP increased cilia percentage to 74.40 ± 7.00 % and increased the length to 4.19 ± 1.41 µm against the 68% with an average of 3.83 µm length for the untreated condition (Figure 3 C,D). Although the effects of the treatments are not statistically significant regarding the cilia percentage, an increase of around 10% in PC frequency may still be considered as biologically interesting. Regarding the length the treatment with ALP was able to restore normal cilia length in TD1 cell line. Similarly to ACH cell line the treatment with both compound on TD1 cell line was able to improve the ciliogenesis process with a positive note for the ALP effects on the cilia length. Contrary to the ACH condition, treatment with both TKI and ALP were not able to reduce the number of PML-NB inside the nucleus (Figure 3 B). Indeed, a total number of 20.696 ± 1.293 and 19.680 ± 1.268 was observed after TKI and ALP administration respectively, not significant against the 20.611 ± 0.791 of the TD1 cell line basal level (Figure 3 B). We hypothesize that the lack of PML-NB number reduction in the nucleus may be due to the too severe senescence phenotype observed in the TD1 cell line as reflected in the transcript analysis that follows.

**Fig. 3.**
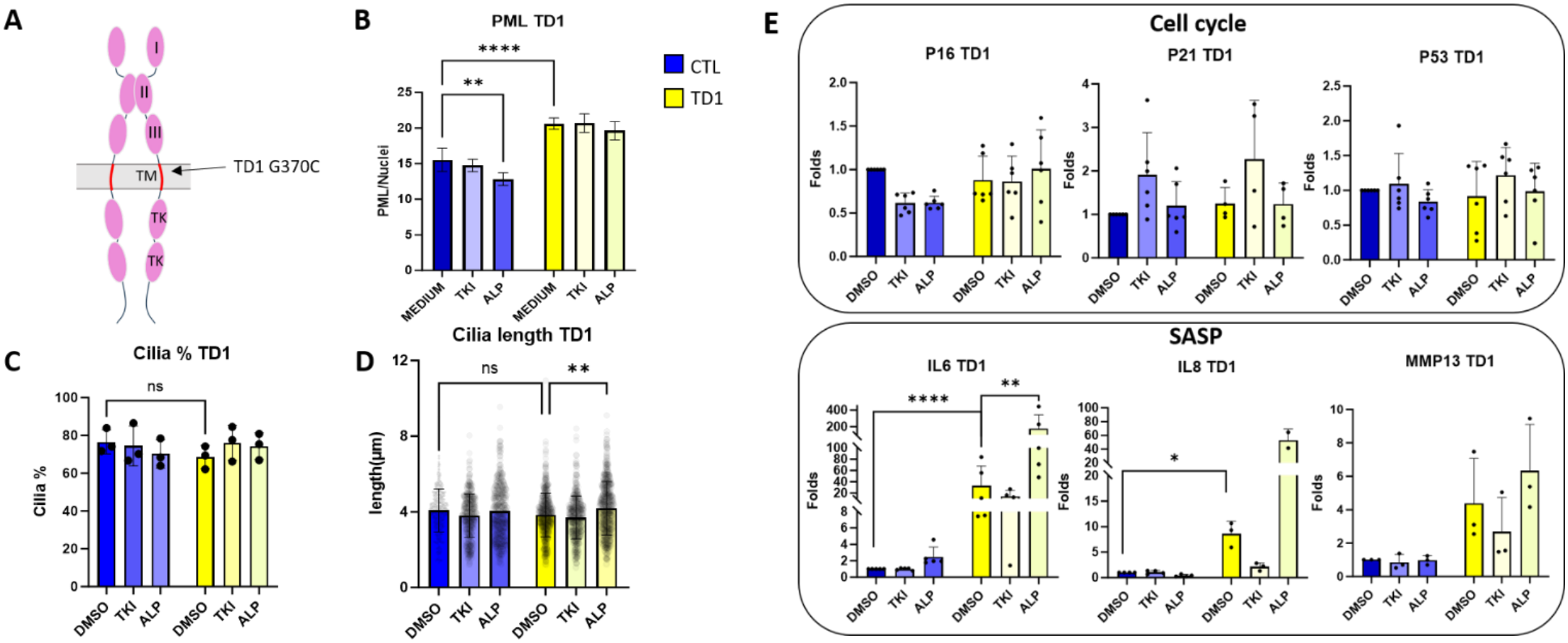
Effects of treatment with TKI and ALP on FGFR3 human immortalized chondrocytes derived from TD1 fetus **A)** Schematic illustration of the G370C mutation in the FGFR3 protein. **B)** Graphical representation of the effects of TKI and ALP on the PML-NB number in CTL and TD1 cell lines (n=6) **C)** Representation of the effect of TKI and ALP on the ciliogenesis process in CTL and TD1 cell lines (n=3) **D)** Graphical representation of the PC length in CTL and TD1 cell lines after TKI and ALP administration. Each dot represents a single PC. **E)** RNA expression fold change for *p16, p21, p53, IL6, IL8, MMP13* after TKI and ALP treatment in CTL and TD1 cell lines. Statistics of the RNA levels change was performed on the Δct. Data are presented as the mean ± SD. Ns non-significant; *P<0.05; **P<0.01; ***P<0.001; ****P<0.0001 by two-way Anova multiple comparison test.

Regarding the effects of the treatments on the cell cycle transcripts the effects of both TKI and ALP were milder in the TD1 cell line compared to the ACH while it was stronger for the SASP related transcripts (Figure 3 E). The only notable change was an increase of *CDKN1A (p21)* transcripts levels after treatment with TKI (3.710 ± 1.058 Δct, 2.267 folds) against the untreated condition (4.584 ± 0.665 Δct, 1.242 folds), observed in all the cell lines present in this study. The other cell cycle genes transcripts levels remained almost unchanged after treatment. Also in this case treatment with both compounds showed a different effect on the SASP transcripts. For TD1 cells, treatment with both compounds showed a different effect on the SASP transcripts. The treatment with TKI reduced SASP gene transcripts levels while ALP led to a strong induction of these transcripts. In particular *IL6* level was significantly induced after treatment with ALP (6.080 ± 1.151 Δct, 117.770 folds) while it was reduced after TKI administration (9.863 ± 1.561 Δct, 14.282 folds) compared to basal condition (8.781 ± 1.301 Δct, 33.109 folds) (Figure 3 E). The same result was observed also for the *IL8* transcripts with an increase for the ALP condition (6.603 ± 1.290 Δct, 53.002 folds) and a reduction for the TKI condition (10.116 ± 2.320 Δct, 2.137 folds) compared to the untreated condition (9.352 ± 0.391 Δct, 8.626 folds) (Figure 3 E). The same was for *MMP13* transcripts with 14.332 ± 1.055 Δct (2.691 folds) for the TKI condition and 12.971 ± 1.182 Δct (6.335 folds) for ALP against the 13.663 ± 0.0989 Δct (4.378 folds) of the untreated (Figure 3E). These results suggest that both molecules are able to modulate ciliogenesis and, even if PML-NB numbers remained unvaried after treatment, the effects of the drugs treatment were instead present for the RT-PCR analysis. Indeed, we demonstrated strong reduction of SASP gene transcripts after TKI administration while the same transcripts were significantly increased after treatment with ALP, similar to what was observed in the ACH cell line.

### TD2 cell line responds to treatment with both Infigratinib and Alprostadil

Then, we studied TD2 human immortalized chondrocytes cell line expressing the p.Lys650Glu variant localized in tyrosine kinase domain of the protein (Figure 4A).

**Fig. 4.**
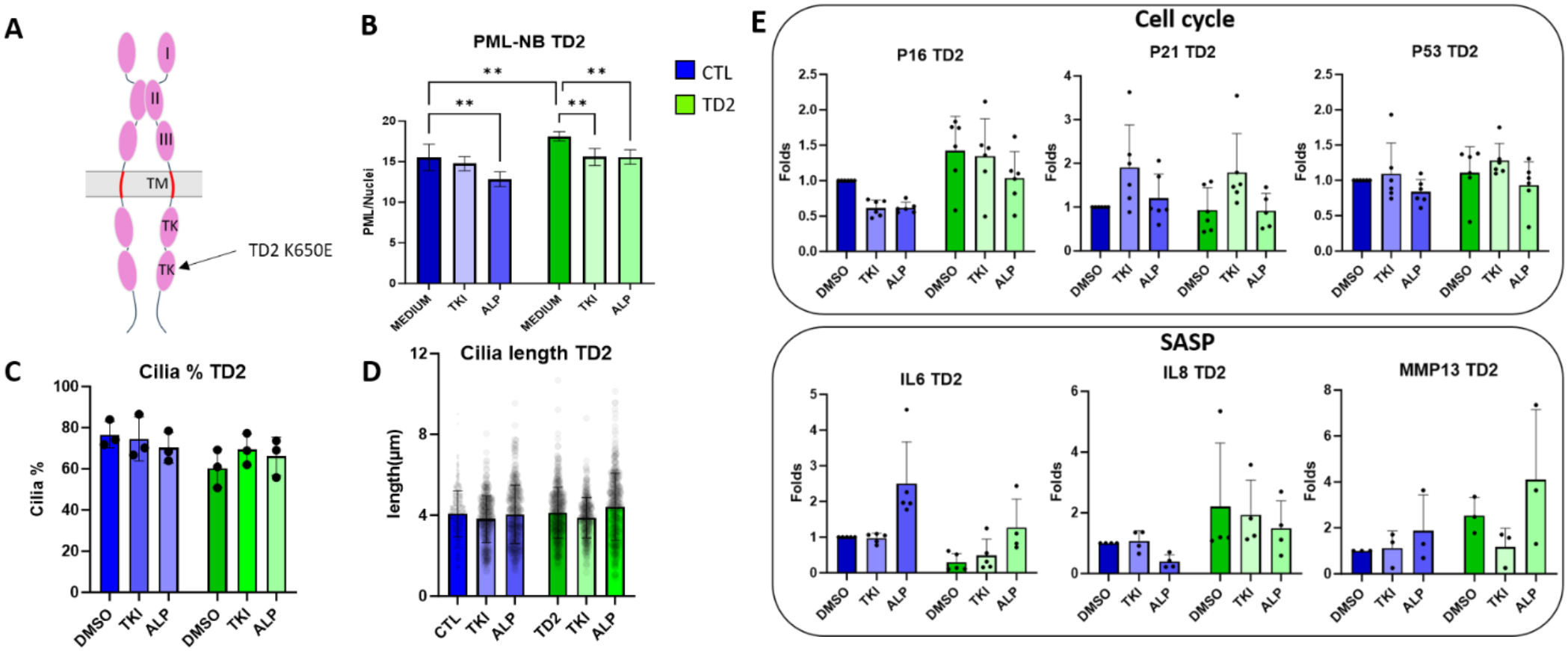
Effects of treatment with TKI and ALP on FGFR3 human immortalized chondrocytes derived from TD2 fetus **A)** Schematic illustration of the K650E mutation on the FGFR3 gene. **B)** Graphical representation of the effects of TKI and ALP on the PML-NB number in CTL and TD2 cell lines (n=6) **C)** Representation of the effect of TKI and ALP on the ciliogenesis process in CTL and TD2 cell lines (n=3) **D)** Graphical representation of the PC length in CTL and TD2 cell lines after TKI and ALP administration. Each dot represents a single PC. **E)** RNA expression fold change for *p16, p21, p53, IL6, IL8, MMP13* after TKI and ALP treatment in CTL and TD2 cell lines. Statistics of the RNA levels change was performed on the Δct. Data are presented as the mean ± SD. Ns non-significant; *P<0.05; **P<0.01; ***P<0.001; ****P<0.0001 by two-way Anova multiple comparison test.

We previously observed that TD2 cell line showed a reduced ratio of PC-positive cells and longer cilia compared to the control (Figure 1 A-C).

Here both TKI and ALP were able to induce ciliogenesis in TD2 (Figure 4 C-D). TKI slightly reduced cilia length while ALP was able to increase it. TKI treatment increased the cilia frequency to 69.39 ± 7.61 % and reduced the length to 3.875 ± 1.001 µm while ALP increased cilia percentage to 66.14 ± 9.27 % and increased the length to 4.417 ± 1.657 µm against the 60% with an average of 4.137 µm length for the untreated condition (Figure 4 C, D). It is interesting to note that, in this context, increase of around 10% in PC frequency may still be considered as biologically interesting.

Considering the PML-NB, treatment with both TKI and ALP were able to significantly reduce their number inside the nucleus. A total number of 15.570 ± 1.052 and 15.567 ± 0.890 was observed after TKI and ALP administration respectively, significant against the 18.121 ± 0.572 of the TD2 cell line basal level (Figure 4 B).

It is remarkable that while the ciliogenesis and PML-NB defects were also present in this cell line the RT-PCR analysis revealed almost normal levels for the cell cycle genes transcripts and SASP in particular, with a less pronounced modulation by the treatments.

RNA expression showed that *CDKN2A (p16)* levels were slightly reduced after treatment with both drugs, 3.348 ± 0.470 Δct (1.345 folds) for TKI and 3.617 ± 0.362 Δct (1.035 folds) for ALP, compared with the basal level (3.247 ± 0.431 Δct, 1.424 folds).

We were also able to observe the increase of *CDKN1A (P21)* transcripts levels after treatment with TKI (3.706 ± 0.604 Δct, 1.794 folds) against the untreated condition (4.717 ± 0.665 Δct, 0.935 folds).

While the overall overexpression of the SASP transcript *IL6* and *IL8* was less pronounced in this cell line and the effects of the treatment was also less evident, *MMP13* was found to be upregulated at the basal level (14.314 ± 1.451 Δct, 2.540 folds) and modulated by TKI (15.642 ± 2.525 Δct, 1.180 folds) and ALP (13.961 ± 0.614 Δct, 4.096) (Figure 4 E). it is important to remark that also in this case the same profile of TKI reduction and ALP increase on the SASP transcripts was conserved in the TD2 cell line (Figure 4 E). This corroborates the idea that these defects are due to the GOF FGFR3 mutation and probably to the cilia defects, and that treatment with prostaglandin agonist may have an effect on the PC and senescence-associated transcripts while being also involved in the inflammation response process.

### Primary chondrocytes derived from mouse model mimicking *Ach* show decreased length of primary cilia, restored after treatment with Infigratinib and EP2 agonist

Finally, after the characterization of the human immortalized chondrocyte cell lines, we performed similar analyses on primary mouse chondrocytes extracted from Ach like mouse models previously described (34), (*Ach*-like fgfr3^Y367C/+^). Here, we analyzed the effects of infigratinib (TKI, 1µM) and the FGFR3 antagonist (-)-epicatechin (EPI) (18) with a prostaglandin agonist (MDT-327). MDT-327 (1µM), is a prostaglandin receptor agonist, like ALP, but specific for the EP2 receptor. This molecule is derived from taprenepag, a previously described molecule linked to the treatment of retinal and renal ciliopathies with a similar profile of action on EP1 2 3 4 agonist, but less prone to metabolization and increased stability (31–33). The second molecule is the FGFR3 antagonist (-)-epicatechin (EPI, 27.6 µM), previously tested for ciliogenesis modulation in the fgfr3 GOF context (18).

The markers analyzed were the same for the ciliogenesis process, while for RT-PCR we performed a deeper screening of markers related to cell cycle regulation (Cyclin-dependent kinase inhibitor 1A, *Cdkn1a* (P21), p53 apoptosis effector related to PMP-22, *Perp* (P53)), Hedgehog pathway (Smoothened, frizzled class receptor, *Smo*, GLI family zinc finger 1, *Gli1*), chondrocyte cell fate (Collagen type II alpha 1 chain, *Col2A1*, Aggrecan *Acan*), mitochondrial wellness (Heat shock protein family D member 1, *Hspd1*, Translocase of outer mitochondrial membrane 22, *Tomm22*) and SASP factor production and inflamation (Nuclear factor of kappa light polypeptide gene enhancer in B cells inhibitor, alpha, *Nfkbia*, Matrix metallopeptidase 3, *Mmp3,* Matrix metallopeptidase 13, *Mmp13*) (primers listed in table 1).

**Table 1.**
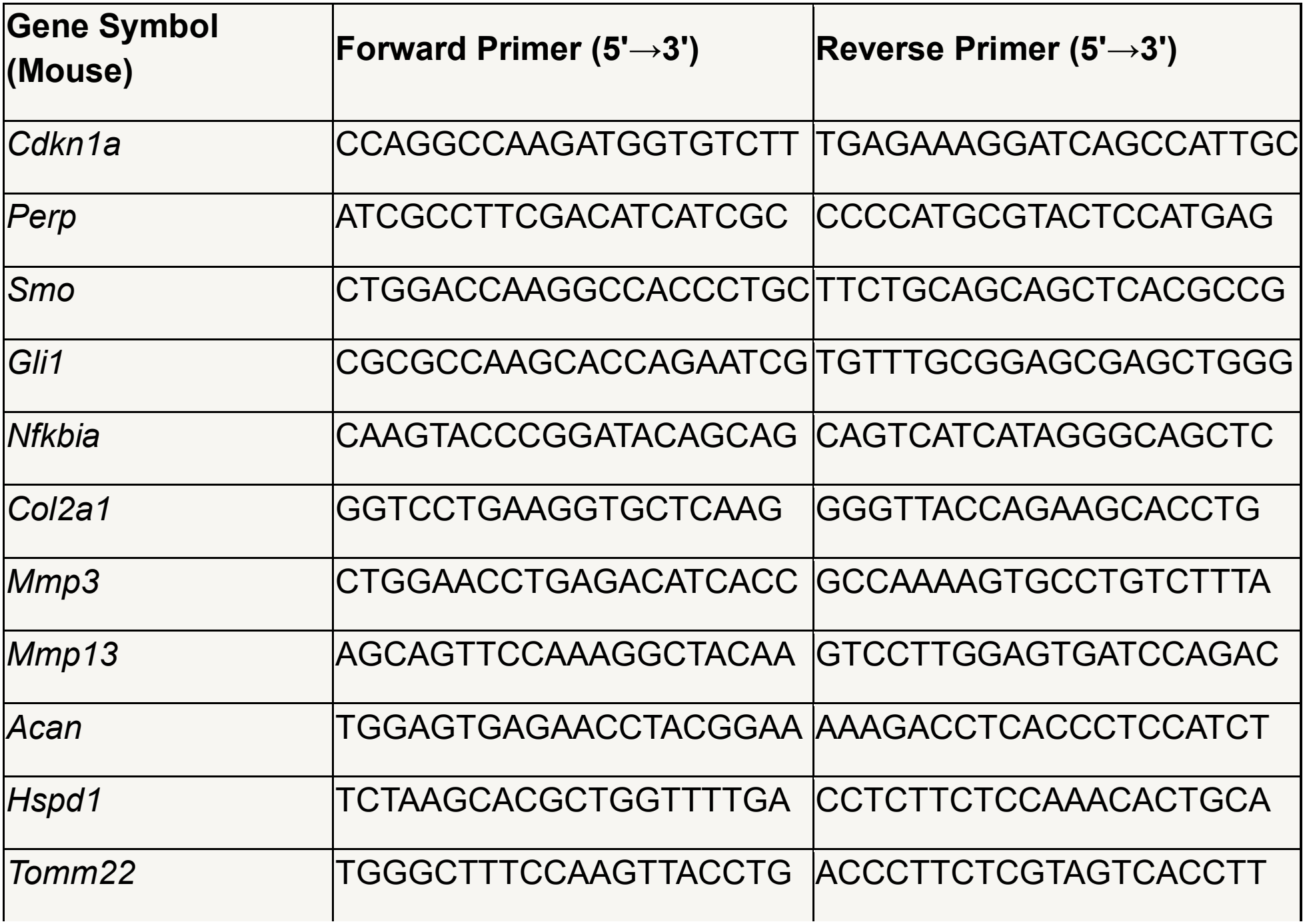
RT-qPCR primers for mouse primary chondrocytes.

**Table 2.** Comparison between the manual and automated protocol for the quantification of primary cilia. All the cell lines displayed a lower percentage of ciliated cells compared to the control cell line with both methods of quantification, confirming that the cell lines affected by gain of function mutations of FGFR3 present less cilia compared to control. Here, it is obvious that the automated analysis of the PC showed a lower proportion of ciliated cells when compared to the one observed with the manual counting. Regarding the treatments with TKI and ALP, in the automated analysis protocol none of the molecules reproduced the same modulation observed in the manual counting experiment regarding the cilia frequency. Here again we found some discrepancy between the two protocols proposed indeed with the automated analysis protocol ACH and TD1 showed longer cilia compared to CTL. On the contrary the TD2 cell lines showed shorter cilia compared to control while in the manual analysis we observe longer cilia for TD2 and shorter cilia for TD1. Moreover, the average length for the automated analysis was longer compared to the manual counting and the effect of the treatment on the length was present only after treatment with ALP but not TKI.

| Condition | Cilia % Manual | Cilia % automated | Cilia length Manual | Cilia length automated (µM) |
|---|---|---|---|---|
| CTL DMSO | 76.63 ± 6.44 | 53.4 ± 6.2 | 4.077 ± 1.14 | 5.151 ± 0.135 |
| CTL TKI | 74.48 ± 10.61 | 51± 4.2 | 3.804 ± 1.154 | 5.22 ± 0.26 |
| CTL ALP | 70.25 ± 7.46 | 48.2 ± 7.8 | 4.04 ± 1.44 | 5.45 ± 0.17 |
| ACH DMSO | 51.20 ± 1.66 | 36.2 ± 9.6 | 4.63 ± 1.87 | 5.413 ± 0.252 |
| ACH TKI | 58.35 ± 5.07 | 37.5 ± 6.1 | 4.49 ± 1.45 | 5.65 ± 0.12 |
| ACH ALP | 56.09 ±1.17 | 29.7 ± 7.8 | 4.48 ± 1.900 | 5.74 ± 0.41 |
| TD1 DMSO | 68.60 ± 6.12 | 35.6 ± 6.9 | 3.83 ± 1.64 | 5.622 ± 0.336 |
| TD1 TKI | 76.144 ± 9.27 | 34.5 ± 3.2 | 3.69 ± 1.13 | 5.75 ± 0.27 |
| TD1 ALP | 74.40 ± 7.00 | 30 ± 3.1 | 4.19 ± 1.4 | 6.03 ± 0.15 |
| TD2 DMSO | 60.31 ± 9.22 | 37.6 ± 6.7 | 4.14 ± 1.26 | 4.873 ± 0.177 |
| TD2 TKI | 69.39 ± 7.61 | 41.1 ± 4.8 | 3.875 ± 1.00 | 4.74 ± 0.08 |
| TD2 ALP | 66.14 ± 9.27 | 40 ± 3.2 | 4.417 ± 1.65 | 5.39 ± 0.07 |

Contrary to the ACH human immortalized chondrocyte cell line, primary chondrocytes derived from *Ach*-like fgfr3^Y367C/+^ mice showed no significant alteration in PC frequency at basal level, with 88.026 ± 4.810 % of ciliated cells compared with 85.201 ± 5.874 % in WT. Treatment with EPI, TKI and MDT-327 also did not significantly modulate PC frequency, indicating no particular defect in the abundance of ciliated cells and remaining in line with previous observations in the same context (Figure 5A).

**Fig. 5.**
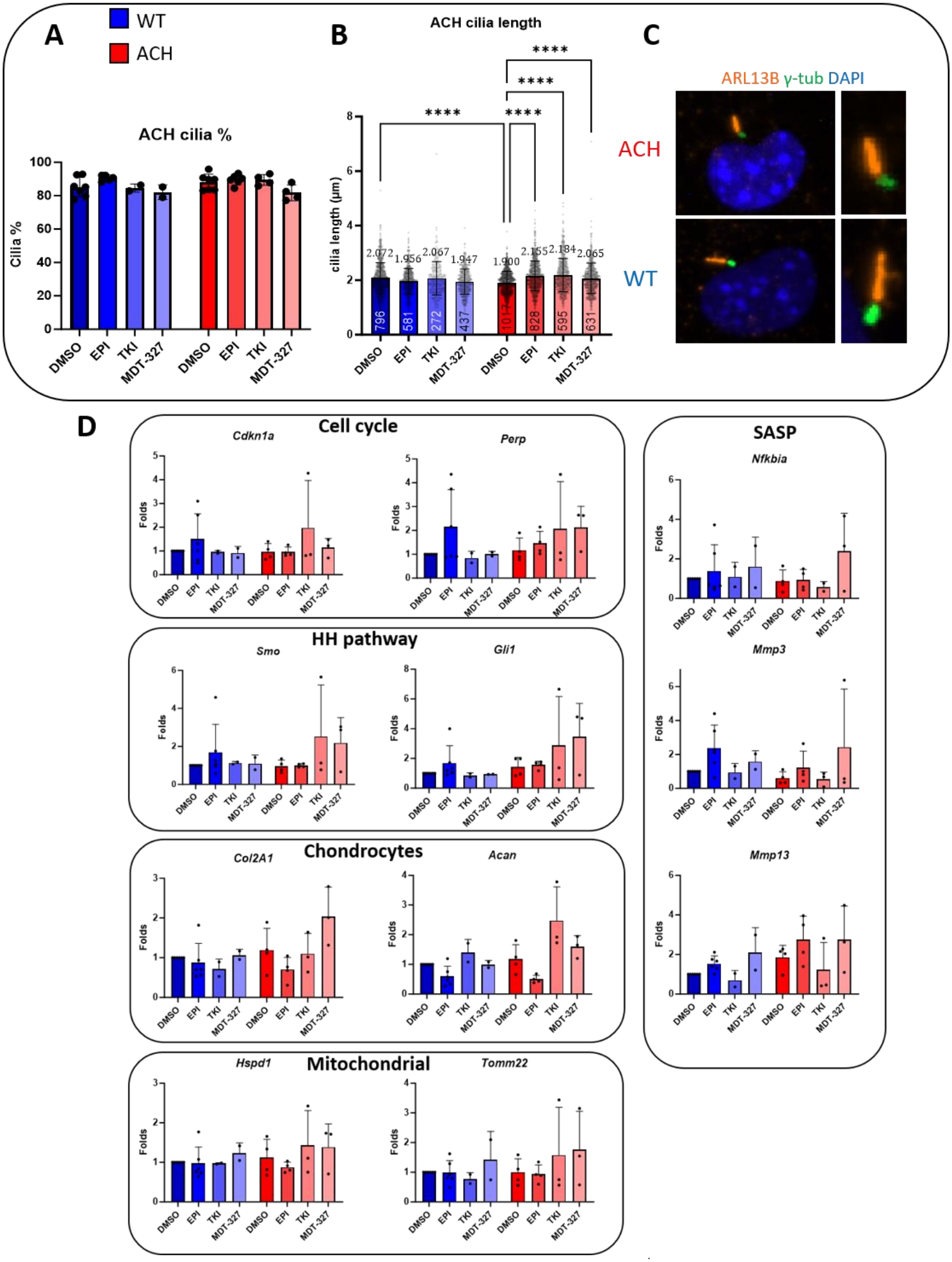
Effects of treatment with EPI, TKI and MDT-327 on FGFR3 mouse primary chondrocytes derived from *Ach* -like fgfr3^Y367C/+^ mouse model **A)** Quantification of primary cilia frequency in basal condition and after treatment with EPI, TKI and MDT-327 in WT (n=7 for DMSO, n=4 for treatments) and *Ach* (n=7 for DMSO, n=4 for treatments) **B)** Measurment of primary cilia length in basal condition and after treatment with EPI, TKI and MDT-327. The number in each bar represent the amount of primary cilia analyzed for the length measurement. **C)** Representative 40X oil immersion objective confocal microscopy images of primary cilia in both ACH and WT. Red: ARL13b, green: γ-tubulin, blue: DAPI. **D)** RNA expression fold change (n between 3 and 7). Statistics of the RNA levels change was performed on the Δct. Data are presented as the mean ± SD. Ns non-significant; *P<0.05; **P<0.01; ***P<0.001; ****P<0.0001 by two-way Anova multiple comparison test.

PC length was measured in the same experiments and wells. As expected from previous studies (16), cilia length was significantly impaired in ACH cells, with a length of 1.900 ± 0.425 µm versus 2.072 ± 0.569 µm in WT, confirming the PC alteration observed in the presence of fgfr3 GOF mutations. Interestingly, treatment with EPI, TKI and MDT-327 alleviated this defect, with cilia lengths of 2.155 ± 0.548 µm, 2.184 ± 0.606 µm and 2.065 ± 0.559 µm, respectively (Figure 5B). The improvement following treatment with EPI and TKI reinforces the idea that primary cilia defects are related to fgfr3 GOF mutations, while the increase in PC size following MDT-327 treatment further supports the possibility that these defects can be alleviated by prostaglandin agonists.

We further investigated the effects of these treatments on markers related to cell cycle progression, PC signaling, chondrocyte phenotype, mitochondrial stress and SASP/inflammatory response by RT-qPCR (Figure 5D). *Ach* primary chondrocytes did not show significant upregulation of the cell cycle markers *P21* or *P53*. Regarding the Hedgehog pathway, basal levels were also not significantly altered. However, TKI and MDT-327 increased *Smo* levels to 3.285 ± 1.527 Δct (2.516 folds) and 3.205 ± 1.242 Δct (2.189 folds), respectively, compared with the *Ach* non-treated control (4.182 ± 0.502 Δct, 0.954 folds). Similarly, *Gli1* levels increased to 8.445 ± 1.792 Δct (2.868 folds) after TKI treatment and 7.802 ± 1.402 Δct (3.463 folds) after MDT-327 treatment compared with the non-treated condition (8.836 ± 0.672 Δct, 1.434 folds), showing a positive upregulation of ciliary related hedgehog pathway. EPI did not show a similar effect on these markers.

A similar effect was observed for chondrocyte-related markers. Although basal *Ach* levels did not show significant changes, TKI increased *Acan* levels (1.131 ± 0.613 Δct, 2.477 folds) but not *Col2A1*, while MDT-327 increased both *Acan* (1.702 ± 0.352 Δct, 1.595 folds) and *Col2A1* (−2.629 ± 0.546 Δct, 2.040 folds) compared with the ACH non-treated condition (ACAN 2.203 ± 0.609 Δct, 1.179 folds ; Col2A1 −1.791 ± 0.730 Δct, 1.191 folds). Again, this effect was not observed following EPI treatment.

Regarding mitochondrial stress markers, neither *Hspd1* nor *Tomm22* showed changes in *Ach* primary chondrocytes or following treatment with EPI, TKI or MDT-327. Investigation of SASP-related markers showed no changes in *Nfkbia* or *Mmp3*, but a non-significant upregulation of *Mmp13* (ACH 7.289 ± 0.593 Δct, 1.853 folds; WT 8.100 ± 0.875 Δct), suggesting an ongoing matrix remodeling process.

Treatment with TKI and MDT-327 showed a profile similar to that observed in human immortalized chondrocytes, with TKI reducing or leaving SASP-related transcripts unaltered, while MDT-327 increased their expression. *Mmp3* and *Mmp13* were decreased after TKI treatment, to 14.82 ± 1.855 Δct (0.542 folds) and 8.401 ± 1.556 Δct (1.229 folds), respectively, and increased after MDT-327 treatment, to 13.26 ± 2.253 Δct (2.428 folds) and 6.871 ± 1.030 Δct (2.735 folds), respectively, compared with the non-treated condition (14.29 ± 0.842 Δct, 0.603 folds, for *MMP3* and 7.289 ± 0.593 Δct, 1.853 folds for *MMP13*). The NFκB downstream activation marker *Nfkbia* was also increased upon MDT-327 administration (6.062 ± 1.880 Δct, 2.394 folds) compared with the basal condition of 7.145 ± 0.991 Δct (0.883 fold), further suggesting an effect of the prostaglandin agonist on the inflammatory process (Figure 5D).

To conclude, we demonstrated the pharmacological modulation of primary cilia in *Ach* primary chondrocytes using three different molecules (EPI, TKI and MDT-327). We further showed that TKI and MDT-327 can partially regulate Hedgehog pathway components, chondrocyte markers and SASP transcription in this context, although these effects were not statistically significant in this study.

### Primary chondrocytes derived from *Hch* mouse model show decreased length of primary cilia, not restored after treatment with Infigratinib and EP2 agonist

Next, we studied PC in primary chondrocytes isolated from *Hch* fgfr3^N534K/+^ exhibiting a mild chondrodysplasia (35). The analyses revealed no significant alteration in primary cilia frequency at basal level, with 84.824 ± 6.722 % of ciliated cells compared with 87.702 ± 5.351 % in WT with no significant regulation after treatment with EPI, TKI and MDT-327 (Figure 6A).

**Fig. 6.**
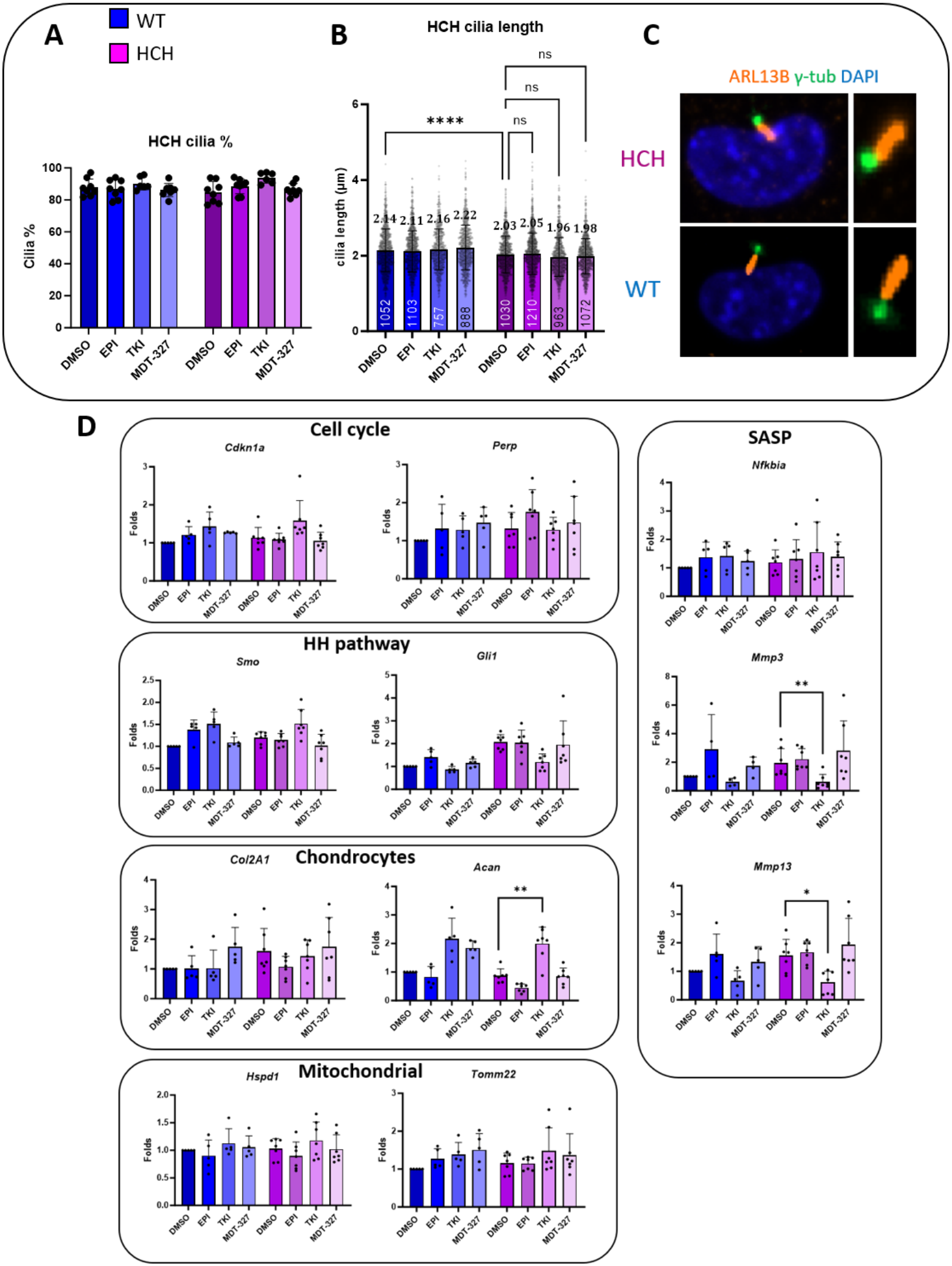
Effects of treatment with EPI, TKI and MDT-327 on FGFR3 mouse primary chondrocytes derived from *Hch fgfr3*^N534K/+^ mouse model **A)** Quantification of primary cilia frequency in basal condition and after treatment with EPI, TKI and MDT-327 in WT (n=8) and *Hch* (n=8) **B)** Measurement of primary cilia length in basal condition and after treatment with EPI, TKI and MDT-327. The number shown in each bar corresponds to the number of primary cilia analyzed for length measurement. **C)** Representative 40X oil immersion objective confocal microscopy images of primary cilia in both HCH and WT. Red: ARL13b, green: γ-tubulin, blue: DAPI. **D)** RNA expression fold change (*Hch* n=7, WT n=5)). Statistics of the RNA levels change was performed on the Δct. Data are presented as the mean ± SD. Ns not significant; *P<0.05; **P<0.01; ***P<0.001; ****P<0.0001 by two-way Anova multiple comparison test.

PC length was measured in the same experiments. PC length was significantly impaired in *Hch* cells, with a length of 2.030 ± 0.490 µm versus 2.142 ± 0.561 µm in WT, confirming the PC alteration observed in the presence of fgfr3 GOF mutations (Figure 6B).

This difference is slightly less severe than the one observed in the *Ach* primary chondrocytes, maybe reflecting the less severe phenotype observed in hypochondroplasia (figure 5 B).

Interestingly, treatment with EPI, TKI and MDT-327 did not alleviate this defect, with cilia lengths of 2.049 ± 0.545 µm, 1.916 ± 0.510 µm and 1.979 ± 0.465 µm, respectively (Figure 6B). We hypothesize that this lack of effects is maybe due to the absence of a strong ciliary defect in this case, reflected as well in the markers analyzed in the section that follows.

To complete these data, we again performed RT-PCR markers PC signaling, chondrocyte phenotype, mitochondrial stress and SASP/inflammatory The only noticeable effects were related to the upregulation of *Acan* in the HCH cell line after treatment with TKI (1.208 ± 0.533 Δct, 1.999 folds) compared to the non-treated condition (2.380 ± 0.370 Δct, 0.870 folds), observed as well in the WT primary chondrocytes.

Also important is to notice the effects of TKI and MDT-327 on the matrix metallopeptidases *Mmp3* and *Mmp13,* Even in this case, as reported for all the precedent cell lines discussed, we have a positive downregulation mediated by TKI while we have an increase, here non statistically significant, after treatment with the prostaglandin agonist MDT-327, confirming once again the modulation profile observed before. Indeed, treatment with TKI reduced *Mmp3* (14.30 ± 1.039 Δct, 0.632 folds) and *Mmp13* (8.893 ± 1.193 Δct, 0.607 folds) expression compared to basal (*Mmp3*: 12.49 ± 0.700 Δct, 1.950 folds; *Mmp13*: 7.261 ± 0.560 Δct, 1.552 folds) while MDT-327 slightly increased both *Mmp3* (12.14 ± 1.041 Δct, 2.798 folds) and *MMP13* (6.989 ± 0.660 Δct, 1.932 folds). Between the other markers, HH pathway and chondrocyte cell markers resulted as positively regulated from both TKI and MDT-327 but without any clear and significant effect.

Taken together these results suggest that as for the ACH-like fgfr3^Y367C/+^ derived primary chondrocytes, also HCH fgfr3^N534K/+^ primary chondrocytes showed a slight alteration in primary cilia length, confirming that this defect is associated with all *fgfr3* GOF mutation. In the particular context of Hch mouse model this defect seems to be slightly less pronounced compared to the *Ach* mouse model, reflecting the less severe manifestation of the related dwarfisms. It is less clear whether these ciliary defect correlate with a senescence-like state in *Hch* fgfr3^N534K/+^ primary chondrocytes. Moreover the pharmacological modulation of both primary cilia and cilia-related markers and SASP seems to be less effective in this model.

## DISCUSSION

In this study, we characterized primary cilia (PC), PML nuclear body (PML-NB) number and senescence-associated transcripts in cellular models of FGFR3-related skeletal dysplasias. These included human immortalized chondrocytes derived from fetuses with ACH (G380R), TD1 (G370C) and TD2 (K650E), as well as primary chondrocytes from Ach-like *fgfr3*^Y367C/+^ and Hch *fgfr3*^N534K/+^ mice (37,38). FGFR3 GOF mutations were associated with impaired ciliogenesis, increased PML-NB number and induction of SASP-associated transcripts. Treatment with the TK antagonist infigratinib and prostaglandin receptor agonists partially modified these defects. These findings are in line with previous observations supporting ciliopathy-like features in ACH and TD mouse and cellular models (15,16) and suggest that primary cilium defects may correlate with the senescence-like state previously described in FGFR3-mutant chondrocytes (24,25).

A first observation is the consistent alteration of the ciliary phenotype across models. All three human mutant cell lines showed a reduced proportion of ciliated cells, while primary chondrocytes from both mouse models showed significantly shorter cilia, with a milder defect in *Hch* than in *Ach*. This is in line with the reported regulation of ciliary length by FGFR3 through phosphorylation and inhibition of ICK (17) and with previously described ciliary defects in ACH and TD models (15,16). However, cilia length was not reduced in the same way between all the human lines. ACH and TD2 showed slightly longer cilia than controls, while TD1 showed shorter cilia. This may be due to differences in the signaling induced by G380R (transmembrane domain), G370C (transmembrane domain), and K650E (Tyrosine kinase domain) mutations, which activate MAPK/ERK and STAT1 to different extents (11,12,26,39), or differences related to the immortalized, 2D culture conditions, which do not reproduce the growth plate environment completely.

Because the dynamic range of cilia length is narrow, small differences may still be meaningful, and robust quantification matters. We therefore used two independent approaches: manual counting of around 500 cilia per condition, evenly distributed across 21 microscopic fields in 3 different experiments, and automated quantification, so that a subtle but reproducible effect would not rest on observer scoring alone.

The two cilia quantification protocols gave similar qualitative results, with all mutant lines showing reduced ciliation, supporting the consistency of this phenotype (Supplementary figure and table 2). However, the automated analysis gave lower ciliation and longer average cilia than manual analysis and did not reproduce treatment-induced changes in cilia frequency while some of the effects regarding the length were preserved (Supplementary figure 2 and table 2). The stringent automated cut-off may preferentially exclude shorter cilia and newly regenerated cilia whose morphology differs from that of spontaneous cilia. Manual analysis has greater sensitivity and allows direct visualization of atypical cilia, while the automated approach has higher throughput, standardization and operator-independence. The two methods should not be considered interchangeable for the quantification. Manual analysis may be preferable for subtle or drug-induced phenotypes, while automated analysis is more suitable for larger screening experiments.

Considering the relationship between PC defects and senescence, we showed that the number of PML-NB cells increased and that the expression of the SASP factors *IL-6, IL-8*, and *MMP-13* was upregulated; both of these phenotypes were altered by treatment in the mutant cell lines. The stress-induced cilium-to-PML-NB pathway, involving ciliary ARL GTPases, UBC9 and FBF1 (23), together with the induction of senescence-associated transcripts, provides a possible mechanism linking the ciliary defect to the senescence-like state. In any case, our results demonstrate an association rather than causality. The senescence-like phenotype was partial and cell line-dependent: *CDKN2A* was not significantly increased, *CDKN1A* was elevated only in ACH, and TD2 showed almost normal cell-cycle and SASP transcripts. Moreover, senescent cells can display longer and more abundant cilia (21), and cilia excision is linked to cell-cycle re-entry (40).In addition, the longer cilia observed in ACH and TD2 could also represent a consequence of the senescence-like state rather than its direct cause. More analysis of this relationship, for example through cilia ablation or rescue followed by time-course analysis of senescence markers, will be required.

The immortalization of the human cell lines is an additional limitation. These cells were generated by SV40 large T antigen transfection (36), that functionally inactivates p53 and pRb, the two major pathways controlling cellular senescence. As a consequence, *p53, p21* and *p16* measurements may not fully reflect the proliferative state. On the other side the detection of increased *p21* is consistent with the increased p21 protein previously reported in the same model (25). The SASP may be affected in a different way because p53 normally restrains inflammatory signaling, while *IL6* and *IL8* transcription through NFκB and C/EBPβ is relatively independent of p53/pRb. As a consequence SASP measurements may provide more robust information than cell-cycle markers in this model, although their absolute levels could be increased by immortalization. The similar findings in non-immortalized mouse primary chondrocytes support this interpretation.

The three human lines also showed differences in the severity of the senescence-like phenotype. TD1 displayed the strongest SASP response, including a 33-fold increase in *IL6* and increased *MMP13,* while TD2 showed nearly normal transcript levels and reduced basal *IL6*. This discrepancy between the severe TD2 phenotype and its weak transcriptional senescence signature may result from differences in K650E signaling, adaptation during cell culture, or post-transcriptional mechanisms not detected by our RT-qPCR panel.

Regarding the therapies, our results support the interpretation that the PC and senescence-associated defects are linked to FGFR3 GOF signaling. Indeed, infigratinib improved ciliogenesis in all human mutant lines and in the Ach-like primary chondrocytes, reduced PML-NB number in ACH and TD2, and reduced or did not markedly affect SASP transcripts. This is consistent with the reported effects of low-dose infigratinib on bone growth in *Ach* mice (27) and with increased annualized height velocity in children with ACH in phase 2 and 3 clinical trials (29,30). These findings raise the possibility that part of the therapeutic effect of FGFR3 inhibition may involve correction of PC and senescence-associated abnormalities. An unexpected finding was increased *CDKN1A (p21)* expression after infigratinib treatment in all cell lines. Because p21 can act both as a senescence-associated cell-cycle inhibitor and as a regulator of chondrocyte differentiation and growth arrest, this may reflect residual stress, feedback associated with cell-cycle re-entry or differentiation-associated induction. Protein analysis will be required to clarify this result.

The prostaglandin agonists produced a more complex response. Alprostadil increased ciliogenesis and cilia length in human immortalized chondrocytes and, in Ach mouse primary chondrocytes, MDT-327 restored cilia length. These effects are consistent with the pro-ciliogenic activity of the prostaglandin-cAMP pathway and enhanced anterograde intraflagellar transport described in ciliopathies (31–33). MDT-327 also increased the Hedgehog markers *Smo* and *Gli1* and the chondrocyte markers *Acan* and *Col2A1* in ACH mouse cells, suggesting a possible anabolic effect. However, both agonists consistently increased SASP-associated genes, including IL6, IL8 and MMP13 and, in mouse cells, *Mmp3* and *Nfkbia.* This response is unlikely to reflect senescence alone. PGE2 can induce IL6 through cAMP/PKA- and PI3K-dependent NFκB activation in human chondrocytes (41), while PGE2-EP receptor signaling can also promote inflammatory and catabolic responses in cartilage (42). Therefore, our transcript data cannot distinguish between modulation of the senescence-like state and direct inflammatory activation by prostaglandin signaling. This represents the main limitation of this approach and supports more optimization of receptor selectivity, dose and exposure, potentially in combination with low-dose FGFR3 inhibition.

Another important result concerns the HCH fgfr3*^N534K/+^* primary chondrocytes. To our knowledge, this is the first description of ciliary defects in HCH, and the milder defect compared with ACH supports the possibility that impaired ciliogenesis is a common feature across the FGFR3 GOF spectrum. None of the three compounds corrected the ciliary phenotype in this model, and the RT-qPCR markers were largely unchanged. This may indicate that the baseline defect is below the range detectable or correctable by these treatments, or that N534K engages a different signaling response from Y367C. These results also suggest that the response to cilia-targeted treatments may depend on the FGFR3 mutation and on disease severity.

To summarize, several limitations should be considered. The human models are immortalized, selected and cultured in 2D and therefore may not fully reproduce growth plate chondrocytes. Ciliogenesis was induced by serum starvation, which maximizes ciliation but is not physiological. The number of biological replicates was modest, and some treatment effects, particularly on cilia frequency, did not reach statistical significance. SASP measurements were performed only at the transcript level, without protein or secretome validation, and cAMP responses were confirmed only in control and ACH cells. Finally, mouse primary chondrocytes were isolated from neonatal rib cages and represent a mixed population, preventing zone-specific conclusions.

These limitations are strong but suggest some possible steps for future studies. The most direct test of the cilia-to-senescence hypothesis would be based on genetic or pharmacological cilia ablation in control cells and cilia rescue in mutant cells, followed by time-resolved analysis of PML-NB, p21 and SASP markers at the protein level. Prostaglandin agonists should also be tested in vivo in FGFR3 GOF mouse models, alone and in combination with infigratinib, with bone growth elongation, growth plate cartilage analyses, FGFR3 downstream signaling pathway activation and inflammatory markers analyses. Moreover, given the growing interest in senescence-targeting strategies in skeletal disease, senomorphic compounds represent an additional therapeutic approach worth to be investigated.

In conclusion, FGFR3 GOF mutations impair ciliogenesis and are associated with a senescence-like, SASP transcripts upregulation, state in human and mouse models of ACH, HCH and TD. We propose the primary cilium defect as a potential contributor to this state and as a possible therapeutic target in FGFR3-related diseases. Infigratinib improved both ciliary and senescence-associated phenotypes, supporting the involvement of FGFR3 signaling in these defects. Prostaglandin agonists also improved ciliogenesis but induced inflammatory and SASP-associated transcripts, highlighting a possible inflammatory, matrix remodeling, profile with this approach. Overall, these findings support further investigation of the relationship between FGFR3 signaling, primary cilia and senescence and suggest that combined modulation of FGFR3 signaling and ciliary function may represent a potential therapeutic strategy for FGFR3-related skeletal dysplasias.

## MATERIALS AND METHODS

### Cell lines

Human immortalized chondrocytes for CTL, ACH, TD1,TD2 were obtained and collected as previously described (36). Human chondrocytes used in the study expressed heterozygous p.Gly380Arg, pGly370Cys, pLys650Glu FGFR3 mutations. After thawing, the cells were cultured in fresh selective medium containing G418 (500 lg/ml geneticin; EuroBio). Selection in G418 was maintained for 2 weeks. The immortalized chondrocytes were cultivated at 37°C with 5% CO2 in “complete medium,” which consists of DMEM medium (4.5 g/L D-glucose, L-glutamine, 110 mg/L sodium pyruvate, GIBCO), supplemented with 10% fetal bovine serum (GIBCO) and 1% penicillin/streptomycin (Invitrogen).

### Mouse Primary chondrocytes extraction and culture

The two *Fgfr3*^Y367C^ and *Fgfr3*^N534K/+^ mouse models have been described previously (37,38). Primary chondrocyte were isolated from the rib-cage of male and female mice between the first and third days after birth (P1-3). Genomic DNA was isolated from tail tips by proteinase-K digestion and extracted with NucleoSpinV R Tissue according to the manufacturer’s instructions (Macherey-Nagel, Germany). PCR was performed using primers as previously described (34). The rib-cage was dissected from mutant and control P1-3 mice and the connective tissue and ossified parts were removed. Ribs were successively digested for 1h at 37°C with Pronase 2 mg/mL (Roche) diluted in PBS. After the first digestion ribs were washed in PBS + streptomycin and penicillin for three times. After the washing the cells were digested in collagenase 3mg/mL (ROCHE) diluted in DMEM-F12-GLUTAMAX I (GIBCO) + antibiotic for 2h at 37°C and vortexed every 30 min. After 2H the ribs were washed again in PBS and digested in freshly prepared collagenase 3mg/mL for 30min. After 30min DMDF12 + 10% FBS (GIBCO) was added to the chondrocytes preparation to stop the collagenase reaction. Cells were centrifuged at 1500 rpm for 10min to pellet the cells. Pellets were then resuspended in DMEM-F12 (10% FBS, 1% pen/strep), counted and seeded at a density of 1,5 x10^5^ in 12 well plates for immunocytochemistry essay and at a density of 3×10^5^ cells for RNA extraction.

### Pharmacological reagents

99% pure powder of Tyrosine kinase inhibitor Infigratinib (BGJ398) was obtained from LC laboratories and diluted in DMSO (Sigma Aldrich) and used at a concentration of 0.1µM in the human immortalized chondrocytes and at a concentration of 1 µM in the mouse primary chondrocytes. The prostaglandin agonists Alprostadil and MDT-327 were obtained from Ederlis and dilute in DMSO (Sigma Aldrich). ALP was used at a concentration of 2 µM and MDT-327 at a concentration of 1 µM. These molecules are able to induce ciliogenesis thanks to a local increase of c-AMP concentration. Both molecules were tested for their ability to induce c-AMP increase in both CTL and ACH cell lines (Supplementary figure 1). FGFR3 antagonist (-)-epicatechin was obtained from Sigma Aldrich (HWI 101708-1) and used at a concentration of 27.6 µM. All the molecules were diluted in DMSO to reach a final 0.04% DMSO concentration in the well.

### Ciliogenesis essay

For the analysis of primary cilia, 150,000 cells were plated on glass coverslips in 12-well plates and maintained in complete medium for 24 hours. Ciliogenesis was subsequently induced by serum deprivation. Immortalized cells were transferred to serum-free DMEM, whereas primary chondrocytes were maintained in serum-free DMEM F-12. For basal ciliogenesis measurements, cells remained under serum-free conditions for 48 hours before fixation. For drug treatments, serum deprivation was performed for 24 hours, followed by a further 24-hour incubation with the compounds of interest in the corresponding serum-free medium. Before addition to the cells, all compounds were diluted in DMSO, resulting in a final concentration of 0.04% DMSO in each well.

Following treatment, cells were fixed in methanol pre-cooled to −20°C for 7 minutes. Samples were then permeabilized and blocked for 1 hour at room temperature in PBS 1X containing 5% Normal Goat Serum (Sigma Aldrich), 3% Bovine Serum Albumin (BSA, Sigma Aldrich) and 0.5% Triton X-100 (Eurobio). Primary cilia were visualized by immunofluorescence using rabbit anti-ARL13B (1:2000, Proteintech, Manchester, UK) to label the ciliary membrane and mouse anti-gamma tubulin (clone GTU-88, 1:5000, Sigma Aldrich) to identify the basal body. Primary antibodies were prepared in PBS 1X supplemented with 3% BSA and 0.1% Triton X-100 and incubated overnight at 4°C.

After washing, secondary staining was performed for 1 hour at room temperature using Alexa555-donkey anti-rabbit and Alexa488-donkey anti-mouse antibodies (1:2000, Thermofisher Scientific), together with DAPI, diluted in the same buffer. Coverslips were mounted onto microscope slides using Fluoromount medium (Sigma Aldrich). Imaging was performed with a Zeiss LSM700 confocal microscope. To ensure comparability between experimental conditions, the exposure time and acquisition settings were kept identical for all samples. Five to seven fields were acquired per sample with a 40X oil immersion objective. Z-stacks were collected at 0.22 μm intervals, with the number of optical sections adjusted for each sample to maximize the capture of the fluorescent signal. For image processing, individual Z-stacks were projected into a single image using the Z-project function of Fiji with maximum intensity projection. The resulting images were used for manual quantification of the ciliary phenotype. Cilia abundance was determined by counting ciliated cells in each field, while cilia length was measured using the counting and measuring tools in Fiji, allowing calculation of the average cilia length for each sample.

### Ciliogenesis essay in high content conditions

For high-content immunocytochemical analysis of ciliogenesis, cells were seeded at a density of 50,000 cells per well in 96-well Cell Carrier Ultra Plates (Perkin Elmer). Cells were first maintained in complete medium for 24 hours before ciliogenesis was induced by serum starvation in DMEM medium for 24 hours. For drug treatment experiments, cells were subsequently exposed to the PGE2 receptor agonists Alprostadil (Edelris) or to the tyrosine kinase inhibitor infigratinib (TKI) (Sigma Aldrich). Compounds were applied for 24 hours, with a final DMSO concentration of 0.04%.

Following treatment, cells were fixed with methanol pre-cooled to −20°C for 7 minutes. Samples were then blocked for 1 hour at room temperature using a solution containing 5% Normal Goat Serum (NGS), 3% Bovine Serum Albumin (BSA) and 0.5% Triton X-100. Primary cilia were visualised by immunofluorescence using rabbit anti-ARL13B antibody (1:1000, Proteintech) to label the ciliary membrane and mouse anti-gamma tubulin antibody (clone GTU-88, 1:5000, Sigma Aldrich) to label the basal body. Primary antibodies were incubated overnight at 4°C. This was followed by incubation with secondary antibodies, Alexa555-Goat anti-Rabbit and Alexa488-Goat anti-Mouse (1:2000, Thermofisher Scientific), together with DAPI staining, for 1 hour at room temperature in the same buffer (Supplementary figure and table 2).

Image acquisition was performed using the Perkin Elmer Opera high-throughput imaging system. A 5X objective was first used to detect DAPI staining and assess cell seeding across the wells. Ciliary structures were subsequently imaged using a 40X water immersion objective, with acquisition of DAPI, Alexa488 and Alexa555 signals. Images were analyzed using Harmony 4.9 software (Perkin Elmer). Automated image segmentation was used to identify and quantify nuclei, basal bodies and primary cilia, with at least 150 cells analyzed per condition.

### PML-NB quantification

PML-NB quantification was performed following the same procedure described in the “Ciliogenesis essay in high content conditions”. A PML-NB antibody (1:1000, Sigma Aldrich) was used to stain PML-NB and DAPI for the nucleus. Imaging was performed using the Perkin Elmer Opera high-throughput imager. The analysis included acquiring images using a 5X objective to detect DAPI and assess cell seeding, and a 40X water objective lens to capture images of PML-NB using DAPI, and Alexa555-Goat anti-Rabbit (1: 2000, Thermofisher Scientific) . Images were processed using Harmony 4.9 Perkin Elmer software, and nuclei and PML bodies of at least 150 cells were quantified using an automated image analysis protocol based on image segmentation. For each picture the average amount of PML-NB per nucleus was calculated.

### Intracellular cAMP quantification

Intracellular cAMP production following drug treatment was quantified using the cAMP-Glo Assay (Promega). Immortalized chondrocytes were seeded in 96-well plates at 50,000 cells per well in complete medium. After 24 hours, the medium was replaced with serum-free DMEM to induce serum starvation. Following 24 hours of serum deprivation, cells were pre-incubated for 10 minutes at 37°C in an incubation buffer consisting of DMEM supplemented with 500 µM isobutyl-1-methylxanthine (IBMX, Sigma Aldrich, Saint Quentin Fallavier, France) and 100 µM 4-(3-butoxy-4-methoxy-benzyl) imidazolidone (Ro20-1724, Sigma Aldrich). Both IBMX and Ro20-1724 act as phosphodiesterase inhibitors, thereby preventing the degradation of intracellular cAMP.

Cells were then treated for 10 minutes at 37°C with either DMSO or the compound of interest, diluted to the appropriate concentration in DMSO and added to the incubation buffer. In parallel, a cAMP standard curve was prepared by serial dilution, comprising 12 concentrations ranging from 0 to 4 µM. All experimental conditions, including the standard curve, were analyzed in triplicate. The remaining steps of the assay were performed according to the manufacturer’s instructions. Luminescence was measured using a Victor luminometer (Perkin Elmer, Villebon-sur-Yvette, France) (Supplementary figure 1).

### Total RNA extraction and RT-qPCR

After 24 hours of culture in serum-free medium, cells were treated with the compounds of interest diluted in DMSO or with DMSO alone as a control for a further 24 hours. Cells were then harvested for total RNA extraction using the RNeasy Micro kit (Qiagen, Les Ulis, France), following the manufacturer’s instructions. RNA concentration and purity were assessed using a NanoDrop-2000 spectrophotometer (Thermofisher Scientific). A total of 250 ng of RNA was subsequently reverse transcribed into cDNA using the Verso cDNA Kit (Thermofisher Scientific, Asnières-sur-Seine, France).

Quantitative real-time PCR (RT-qPCR) was performed using the CFX system (Bio-Rad), with SYBR Green used for fluorescence detection. Human GAPDH and mouse RPLP0 mRNA levels were used as reference genes for data normalization. No-template control (NTC) reactions were included as negative controls. Relative gene expression was calculated using the 2−ΔΔCT method. The primer sequences used for RT-qPCR are listed in supplementary Table 1.

**Supp. fig.1.**
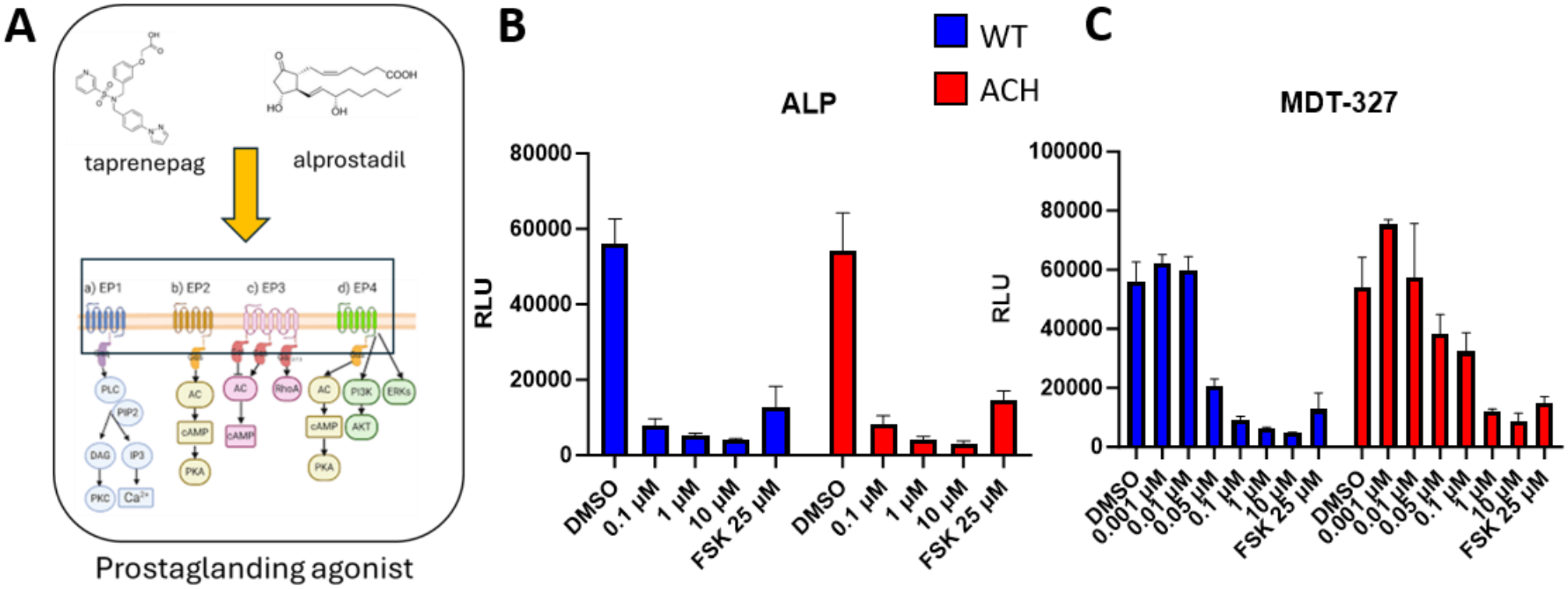
cAMP induction after treatment with ALP and MDT-327 in CTL and ACH human immortalized chondrocytes derived from fetus. **A)** Schematic representation of the prostaglandin agonist mechanism of action. B) c-AMP dose-response curve after ALP administration. **C)** c-AMP dose-response curve after MDT-327 administration. Result expressed as Relative Light Unit (RLU). RLU are inversely proportional to cAMP abundance (the lower the RLU the higher the cAMP).

**Supp. Fig. 2.**
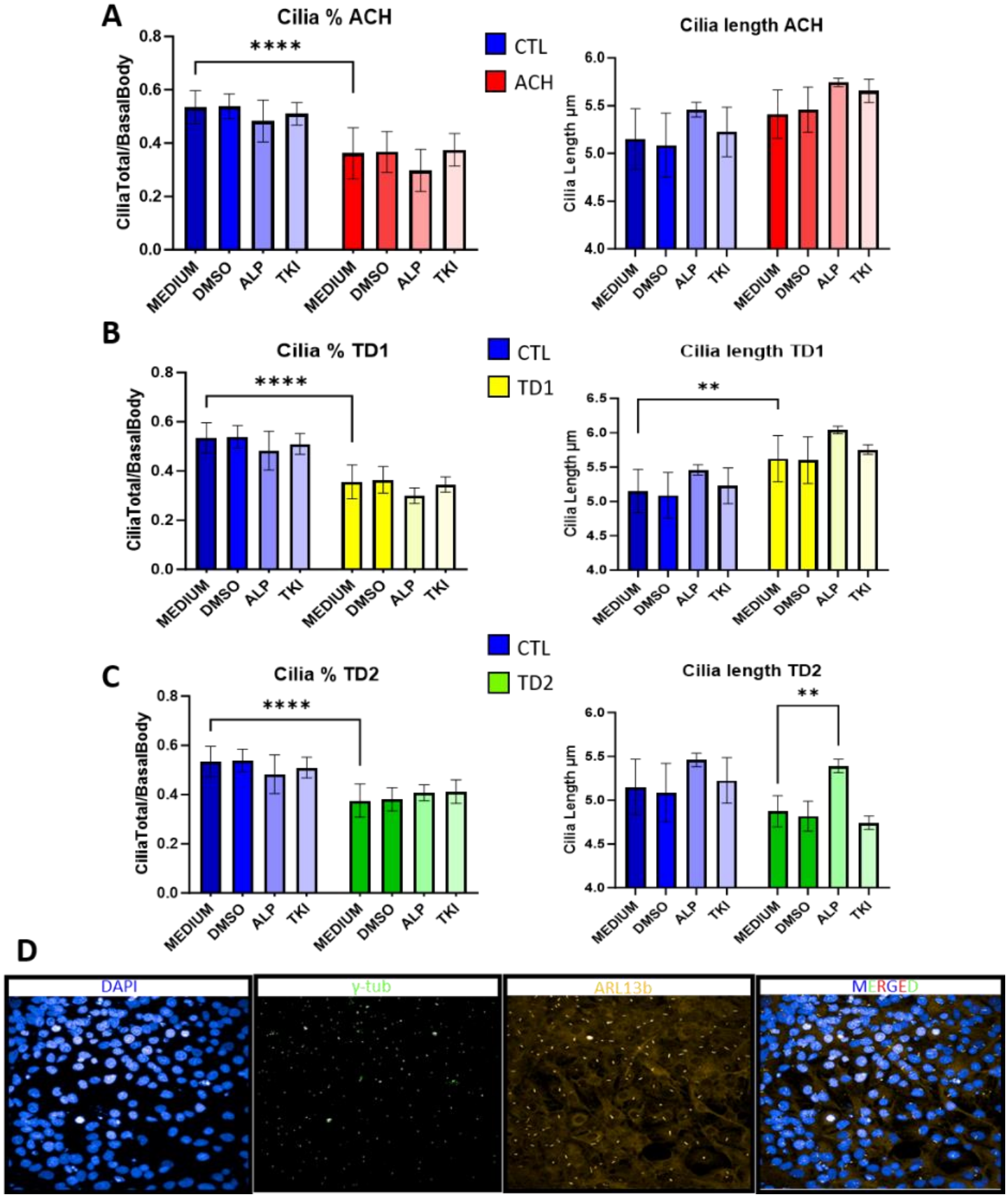
Automated analysis of primary cilia in CTL, ACH, TD1, TD2. **A)** graphical representation of the proportion of ciliated cells and their length in the ACH human immortalized cell line. Basal condition and treatment with TKI and ALP are presented in the graph. **B)** graphical representation of the proportion of ciliated cells and their length in the TD1 human immortalized cell line. Basal condition and treatment with TKI and ALP are presented in the graph. **C)** graphical representation of the proportion of ciliated cells and their length in the TD2 human immortalized cell line. Basal condition and treatment with TKI and ALP are presented in the graph. **D)** representative example of the pictures collected at the Opera Phenix confocal microscope. Blue: DAPI, green: γ-tubulin, red: ARL13-B. Condition CTL DMSO. Data are presented as the mean ± SD. Ns non-significant; *P<0.05; **P<0.01; ***P<0.001; ****P<0.0001 by two-way Anova multiple comparison test.

## Notes

### Competing Interest Statement

The authors have declared no competing interest.

### Funding

- EU Horizon Europe MSCA Doctoral Network

## REFERENCES

1. Anvarian Z, Mykytyn K, Mukhopadhyay S, Pedersen LB, Christensen ST. Cellular signalling by primary cilia in development, organ function and disease. Nat Rev Nephrol. 2019 Apr;15(4):199–219. doi:10.1038/s41581-019-0116-9 PubMed PMID: 30733609; PubMed Central PMCID: PMC6426138.

2. de Andrea CE, Wiweger M, Prins F, Bovée JVMG, Romeo S, Hogendoorn PCW. Primary cilia organization reflects polarity in the growth plate and implies loss of polarity and mosaicism in osteochondroma. Lab Investig J Tech Methods Pathol. 2010 Jul;90(7):1091–101. doi:10.1038/labinvest.2010.81 PubMed PMID: 20421870.

3. Ruhlen R, Marberry K. The chondrocyte primary cilium. Osteoarthritis Cartilage. 2014 Aug;22(8):1071–6. doi:10.1016/j.joca.2014.05.011 PubMed PMID: 24879961.

4. Wann AKT, Zuo N, Haycraft CJ, Jensen CG, Poole CA, McGlashan SR, et al. Primary cilia mediate mechanotransduction through control of ATP-induced Ca2+ signaling in compressed chondrocytes. FASEB J. 2012;26(4):1663–71. doi:10.1096/fj.11-193649

5. Chang CF, Ramaswamy G, Serra R. Depletion of primary cilia in articular chondrocytes results in reduced Gli3 repressor to activator ratio, increased Hedgehog signaling, and symptoms of early osteoarthritis. Osteoarthritis Cartilage. 2012 Feb;20(2):152–61. doi:10.1016/j.joca.2011.11.009 PubMed PMID: 22173325; PubMed Central PMCID: PMC3260404.

6. Irianto J, Ramaswamy G, Serra R, Knight MM. Depletion of chondrocyte primary cilia reduces the compressive modulus of articular cartilage. J Biomech. 2014 Jan 22;47(2):579–82. doi:10.1016/j.jbiomech.2013.11.040 PubMed PMID: 24345381; PubMed Central PMCID: PMC3899052.

7. McGlashan SR, Cluett EC, Jensen CG, Poole CA. Primary cilia in osteoarthritic chondrocytes: from chondrons to clusters. Dev Dyn Off Publ Am Assoc Anat. 2008 Aug;237(8):2013–20. doi:10.1002/dvdy.21501 PubMed PMID: 18330928.

8. Huber C, Cormier-Daire V. Ciliary disorder of the skeleton. Am J Med Genet C Semin Med Genet. 2012 Aug 15;160C(3):165–74. doi:10.1002/ajmg.c.31336 PubMed PMID: 22791528.

9. Schmidts M. Clinical genetics and pathobiology of ciliary chondrodysplasias. J Pediatr Genet. 2014 Nov;3(2):46–94. doi:10.3233/PGE-14089 PubMed PMID: 25506500; PubMed Central PMCID: PMC4262788.

10. Zhang W, Taylor SP, Ennis HA, Forlenza KN, Duran I, Li B, et al. Expanding the genetic architecture and phenotypic spectrum in the skeletal ciliopathies. Hum Mutat. 2018 Jan;39(1):152–66. doi:10.1002/humu.23362 PubMed PMID: 29068549; PubMed Central PMCID: PMC6198324.

11. Rousseau F, Bonaventure J, Legeai-Mallet L, Pelet A, Rozet JM, Maroteaux P, et al. Mutations in the gene encoding fibroblast growth factor receptor-3 in achondroplasia. Nature. 1994 Sep 15;371(6494):252–4. doi:10.1038/371252a0 PubMed PMID: 8078586.

12. Webster MK, Donoghue DJ. Constitutive activation of fibroblast growth factor receptor 3 by the transmembrane domain point mutation found in achondroplasia. EMBO J. 1996 Feb 1;15(3):520–7. PubMed PMID: 8599935; PubMed Central PMCID: PMC449970.

13. Ornitz DM, Legeai-Mallet L. Achondroplasia: Development, pathogenesis, and therapy. Dev Dyn Off Publ Am Assoc Anat. 2017 Apr;246(4):291–309. doi:10.1002/dvdy.24479 PubMed PMID: 27987249; PubMed Central PMCID: PMC5354942.

14. Horike N, Oura S, Koyamatsu S, Tanaka N, Iimori Y, Fujita K, et al. Excess FGFR3 signaling in achondroplasia disrupts turnover of resting zone chondrocytes via CREB signaling. Nat Commun. 2026 Feb 26;17(1):1856. doi:10.1038/s41467-026-69507-9 PubMed PMID: 41748604; PubMed Central PMCID: PMC12946275.

15. Kunova Bosakova M, Varecha M, Hampl M, Duran I, Nita A, Buchtova M, et al. Regulation of ciliary function by fibroblast growth factor signaling identifies FGFR3-related disorders achondroplasia and thanatophoric dysplasia as ciliopathies. Hum Mol Genet. 2018 Mar 15;27(6):1093–105. doi:10.1093/hmg/ddy031 PubMed PMID: 29360984; PubMed Central PMCID: PMC5886260.

16. Martin L, Kaci N, Estibals V, Goudin N, Garfa-Traore M, Benoist-Lasselin C, et al. Constitutively-active FGFR3 disrupts primary cilium length and IFT20 trafficking in various chondrocyte models of achondroplasia. Hum Mol Genet. 2018 Jan 1;27(1):1–13. doi:10.1093/hmg/ddx374 PubMed PMID: 29040558.

17. Kunova Bosakova M, Nita A, Gregor T, Varecha M, Gudernova I, Fafilek B, et al. Fibroblast growth factor receptor influences primary cilium length through an interaction with intestinal cell kinase. Proc Natl Acad Sci U S A. 2019 Mar 5;116(10):4316–25. doi:10.1073/pnas.1800338116 PubMed PMID: 30782830; PubMed Central PMCID: PMC6410813.

18. Martin L, Kaci N, Benoist-Lasselin C, Mondoloni M, Decaudaveine S, Estibals V, et al. Theobroma cacao improves bone growth by modulating defective ciliogenesis in a mouse model of achondroplasia. Bone Res. 2022 Jan 25;10(1):8. doi:10.1038/s41413-021-00177-7 PubMed PMID: 35078974; PubMed Central PMCID: PMC8789790.

19. Hernandez-Segura A, Nehme J, Demaria M. Hallmarks of Cellular Senescence. Trends Cell Biol. 2018 Jun;28(6):436–53. doi:10.1016/j.tcb.2018.02.001 PubMed PMID: 29477613.

20. Coryell PR, Diekman BO, Loeser RF. Mechanisms and therapeutic implications of cellular senescence in osteoarthritis. Nat Rev Rheumatol. 2021 Jan;17(1):47–57. doi:10.1038/s41584-020-00533-7 PubMed PMID: 33208917; PubMed Central PMCID: PMC8035495.

21. Breslin L, Prosser SL, Cuffe S, Morrison CG. Ciliary abnormalities in senescent human fibroblasts impair proliferative capacity. Cell Cycle. 2014;13(17):2773–9. doi:10.4161/15384101.2015.945868 PubMed PMID: 25486364; PubMed Central PMCID: PMC4613152.

22. Jeffries EP, Di Filippo M, Galbiati F. Failure to reabsorb the primary cilium induces cellular senescence. FASEB J Off Publ Fed Am Soc Exp Biol. 2019 Apr;33(4):4866–82. doi:10.1096/fj.201801382R PubMed PMID: 30596512; PubMed Central PMCID: PMC6436649.

23. Ma X, Zhang Y, Zhang Y, Zhang X, Huang Y, He K, et al. A stress-induced cilium-to-PML-NB route drives senescence initiation. Nat Commun. 2023 Apr 3;14(1):1840. doi:10.1038/s41467-023-37362-7 PubMed PMID: 37019904; PubMed Central PMCID: PMC10076330.

24. Krejci P, Prochazkova J, Smutny J, Chlebova K, Lin P, Aklian A, et al. FGFR3 signaling induces a reversible senescence phenotype in chondrocytes similar to oncogene-induced premature senescence. Bone. 2010 Jul;47(1):102–10. doi:10.1016/j.bone.2010.03.021 PubMed PMID: 20362703; PubMed Central PMCID: PMC3087869.

25. Legeai-Mallet L, Benoist-Lasselin C, Munnich A, Bonaventure J. Overexpression of FGFR3, Stat1, Stat5 and p21Cip1 correlates with phenotypic severity and defective chondrocyte differentiation in FGFR3-related chondrodysplasias. Bone. 2004 Jan 1;34(1):26–36. doi:10.1016/j.bone.2003.09.002

26. Su WC, Kitagawa M, Xue N, Xie B, Garofalo S, Cho J, et al. Activation of Stat1 by mutant fibroblast growth-factor receptor in thanatophoric dysplasia type II dwarfism. Nature. 1997 Mar 20;386(6622):288–92. doi:10.1038/386288a0 PubMed PMID: 9069288.

27. Demuynck B, Flipo J, Kaci N, Dambkowski C, Paull M, Muslimova E, et al. Low–dose infigratinib increases bone growth and corrects growth plate abnormalities in an achondroplasia mouse model. J Bone Miner Res. 2024 Jun 1;39(6):765–74. doi:10.1093/jbmr/zjae051

28. Demuynck B, Shah BP, Mayeux F, Vasseur L, Barbault F, Ding J, et al. Infigratinib low dose therapy is an effective strategy to treat hypochondroplasia. J Bone Miner Res. 2025 Nov 1;40(11):1255–64. doi:10.1093/jbmr/zjaf088

29. Savarirayan R, De Bergua JM, Arundel P, Salles JP, Saraff V, Delgado B, et al. Oral Infigratinib Therapy in Children with Achondroplasia. N Engl J Med. 2025 Feb 27;392(9):865–74. doi:10.1056/NEJMoa2411790 PubMed PMID: 39555818.

30. Savarirayan R, Hoover-Fong J, Irving M, Arundel P, Bergua JM de, Campeau PM, et al. Phase 3 Trial of Oral Infigratinib in Children with Achondroplasia. N Engl J Med. 2026 Sep 2;395(9):859–69. doi:10.1056/NEJMoa2604565

31. Garcia H, Serafin AS, Silbermann F, Porée E, Viau A, Mahaut C, et al. Agonists of prostaglandin E2 receptors as potential first in class treatment for nephronophthisis and related ciliopathies. Proc Natl Acad Sci U S A. 2022 May 3;119(18):e2115960119. doi:10.1073/pnas.2115960119 PubMed PMID: 35482924; PubMed Central PMCID: PMC9170064.

32. Garcia H, Serafin A, Silbermann F, Poree E, Mahaut C, Viau A, et al. Prostaglandin E1 as therapeutic molecule for Nephronophthisis and related ciliopathies [Internet]. bioRxiv; 2022 [cited 2026 Sep 19]. p. 2022.01.21.477191. Available from: https://www.biorxiv.org/content/10.1101/2022.01.21.477191v1 doi:10.1101/2022.01.21.477191

33. Malglaive F, Barny I, Revy S, Obringer C, Menguy L, Machroub S, et al. A Mutation-Agnostic EP2–cAMP–Driven Strategy Restores Ciliogenesis and Retinal Function in Ciliopathies [Internet]. Research Square; 2025 [cited 2026 Oct 13]. Available from: https://www.researchsquare.com/article/rs-8000675/v1 doi:10.21203/rs.3.rs-8000675/v1

34. Jin D, Zhong TP. Prostaglandin signaling in ciliogenesis and development. J Cell Physiol. 2022 Jun;237(6):2632–43. doi:10.1002/jcp.30659 PubMed PMID: 34927727.

35. Ansari SS, Dillard ME, Zhang Y, Austria MA, Boatwright N, Shelton EL, et al. Sonic Hedgehog activates prostaglandin signaling to stabilize primary cilium length. J Cell Biol. 2024 Sep 2;223(9):e202306002. doi:10.1083/jcb.202306002 PubMed PMID: 38856684; PubMed Central PMCID: PMC11166601.

36. Benoist-Lasselin C, Gibbs L, Heuertz S, Odent T, Munnich A, Legeai-Mallet L. Human immortalized chondrocytes carrying heterozygous FGFR3 mutations: an in vitro model to study chondrodysplasias. FEBS Lett. 2007 Jun 12;581(14):2593–8. doi:10.1016/j.febslet.2007.04.079 PubMed PMID: 17507011.

37. Pannier S, Couloigner V, Messaddeq N, Elmaleh-Bergès M, Munnich A, Romand R, et al. Activating Fgfr3 Y367C mutation causes hearing loss and inner ear defect in a mouse model of chondrodysplasia. Biochim Biophys Acta. 2009 Feb;1792(2):140–7. doi:10.1016/j.bbadis.2008.11.010 PubMed PMID: 19073250.

38. Loisay L, Komla-Ebri D, Morice A, Heuzé Y, Viaut C, de La Seiglière A, et al. Hypochondroplasia gain-of-function mutation in FGFR3 causes defective bone mineralization in mice. JCI Insight. 2023 Jun 22;8(12):e168796. doi:10.1172/jci.insight.168796 PubMed PMID: 37345656; PubMed Central PMCID: PMC10371252.

39. Ornitz DM, Legeai-Mallet L. Achondroplasia: Development, pathogenesis, and therapy. Dev Dyn. 2017;246(4):291–309. doi:10.1002/dvdy.24479

40. Phua SC, Chiba S, Suzuki M, Su E, Roberson EC, Pusapati GV, et al. Dynamic Remodeling of Membrane Composition Drives Cell Cycle through Primary Cilia Excision. Cell. 2017 Jan 12;168(1–2):264–279.e15. doi:10.1016/j.cell.2016.12.032 PubMed PMID: 28086093; PubMed Central PMCID: PMC5660509.

41. Wang P, Zhu F, Konstantopoulos K. Prostaglandin E2 induces interleukin-6 expression in human chondrocytes via cAMP/protein kinase A-and phosphatidylinositol 3-kinase-dependent NF-kappaB activation. Am J Physiol Cell Physiol. 2010 Jun;298(6):C1445–1456. doi:10.1152/ajpcell.00508.2009 PubMed PMID: 20457835; PubMed Central PMCID: PMC2889633.

42. Li X, Ellman M, Muddasani P, Wang JHC, Cs-Szabo G, van Wijnen AJ, et al. Prostaglandin E2 and its cognate EP receptors control human adult articular cartilage homeostasis and are linked to the pathophysiology of osteoarthritis. Arthritis Rheum. 2009;60(2):513–23. doi:10.1002/art.24258

